# HighBot: a vision-guided automated platform for peptide disulfide cyclization

**DOI:** 10.64898/2026.12.07.771828

**Authors:** Jianbo Sun, Wentong Wang, Chengyun Zhang, Kangnan Cao, Jinlin Wang, Jisong Mo, Manjun Zhang, Yaling Wu, Hongliang Duan

## Abstract

The macrocyclic architecture of cyclic peptides and their potential for oral bioavailability make them attractive candidates for drug discovery. Disulfide bond formation is an important strategy for peptide cyclization. In colorimetrically monitored disulfide cyclization, as exemplified by iodine-mediated oxidation, the solution must be stirred continuously during reagent addition with further doses added as the color fades, making manual operation time-consuming. Here, we present HighBot, a vision-guided automation platform that integrates programmable liquid dispensing with real-time image analysis. HighBot maintains magnetic stirring while continuously monitoring the solution color to control reagent dosing, detect the colorimetric endpoint, and recheck the color after dosing to determine whether additional reagent is needed. To evaluate HighBot’s performance, we used the platform to prepare cyclic peptides of different lengths and obtained the target compounds. By linking real-time color monitoring to reagent dosing, HighBot offers an approach to automating other chemical reactions that rely on visual checks.

## 1. Introduction

Cyclic peptides are attractive drug discovery candidates owing to their macrocyclic scaffolds, proteolytic resistance, and potential for oral bioavailability.^1^ Many disease-relevant protein–protein interactions (PPIs) involve large, flat interfaces that are difficult to target with conventional small molecules. Linear peptides and protein-based biologics can also suffer from limitations such as rapid enzymatic degradation and poor membrane permeability.^2–4^ However, cyclic peptides can combine the chemical tunability of small molecules with the target affinity and selectivity of biologics.^5–8^ Currently, dozens of cyclic peptide drugs are in clinical use, many of which rely on intramolecular disulfide bonds to maintain their bioactive conformations. Examples include oxytocin, which regulates smooth muscle contraction; vasopressin, which regulates water balance and blood pressure; and octreotide and lanreotide, which are used to treat neuroendocrine tumors and acromegaly.^9,10^

Laboratory-scale preparation of cyclic peptides remains time-consuming.^11^ For disulfide-bridged peptides, the linear precursor is first assembled by solid-phase peptide synthesis, and its cysteine thiols are then oxidized to form an intramolecular disulfide bond. During this step, the amount of oxidant must be controlled to drive cyclization while limiting side reactions such as intermolecular cross-linking, aggregation, and side-chain modification. In reactions monitored by color, this often involves slow, dropwise addition and repeated visual checks to confirm the endpoint.^12,13^ As peptide libraries grow, the attention required to monitor each reaction makes it harder to prepare candidates efficiently and reproducibly.^14^

Modular automation platforms have been developed to support chemical synthesis and screening.^15^ Their components can be reconfigured for different reactions, which can simplify maintenance and give users greater control over data collection.^16,17^ Some platforms integrate weighing, spectroscopy, mass spectrometry, or imaging with liquid-handling workstations or desktop robotic arms.^18^ Others, including the Chemputer, use software to coordinate modules for liquid transfer, stirred reactions, and workup.^19,20^ Smaller systems built with open-source control hardware and custom parts have also combined dosing, stirring, and *in situ* monitoring for specific reaction steps.^21,22^ Camera-based monitoring has been used to detect endpoints in acid–base titrations, assess color changes in redox reactions, and track reaction progress.^23– 26^ A simple way to control dosing is to stop the pump when the color signal first crosses a preset threshold.^27^ This approach can stop dosing too soon if the color is still changing as the reagent mixes or the reaction proceeds after the pump stops.^28^

Iodine-mediated disulfide cyclization illustrates both problems.^29^ Molecular iodine oxidizes two cysteine thiols on a linear peptide to form an intramolecular disulfide bond and is itself reduced to colorless iodide.^30^ A slight excess of unreacted iodine gives the solution a persistent pale-yellow color that serves as a visual endpoint.^31^ During addition, however, a fresh iodine droplet can briefly color the solution near the point of entry before it mixes, causing an early threshold crossing.^32,33^ After the pump stops, residual reduced peptide can continue to consume iodine, and the yellow color may fade over tens of seconds to several minutes. Further iodine can then be added as needed, while limiting excess oxidant that can promote side reactions such as amino acid side-chain oxidation.^34,35^ An operator can make these adjustments by watching the reaction, but repeated checks and additions become difficult to manage as the number of samples increases.^36^

Here, we present HighBot, a vision-guided platform for automated peptide disulfide cyclization (Fig. 1).^37^ HighBot moves each vial in turn to a fixed station for iodine dispensing, magnetic stirring, and imaging. During dosing, the pump stops when the color change covers a sufficient fraction of the monitored region and persists across consecutive frames. HighBot then continues stirring for a set period and rechecks the solution color. If the color fades below the recheck criteria, the system adds more iodine to the same vial. Once the color remains stable at recheck, the stage advances to the next vial. HighBot records frame-level image metrics and dosing events throughout the run. We evaluated sequential operation in a four-vial run, used offline replay of recorded images to assess how the persistence criterion affected pump-stop timing, and characterized the products from six peptides of 9–16 residues by LC–MS.^38^

**Fig. 1.**
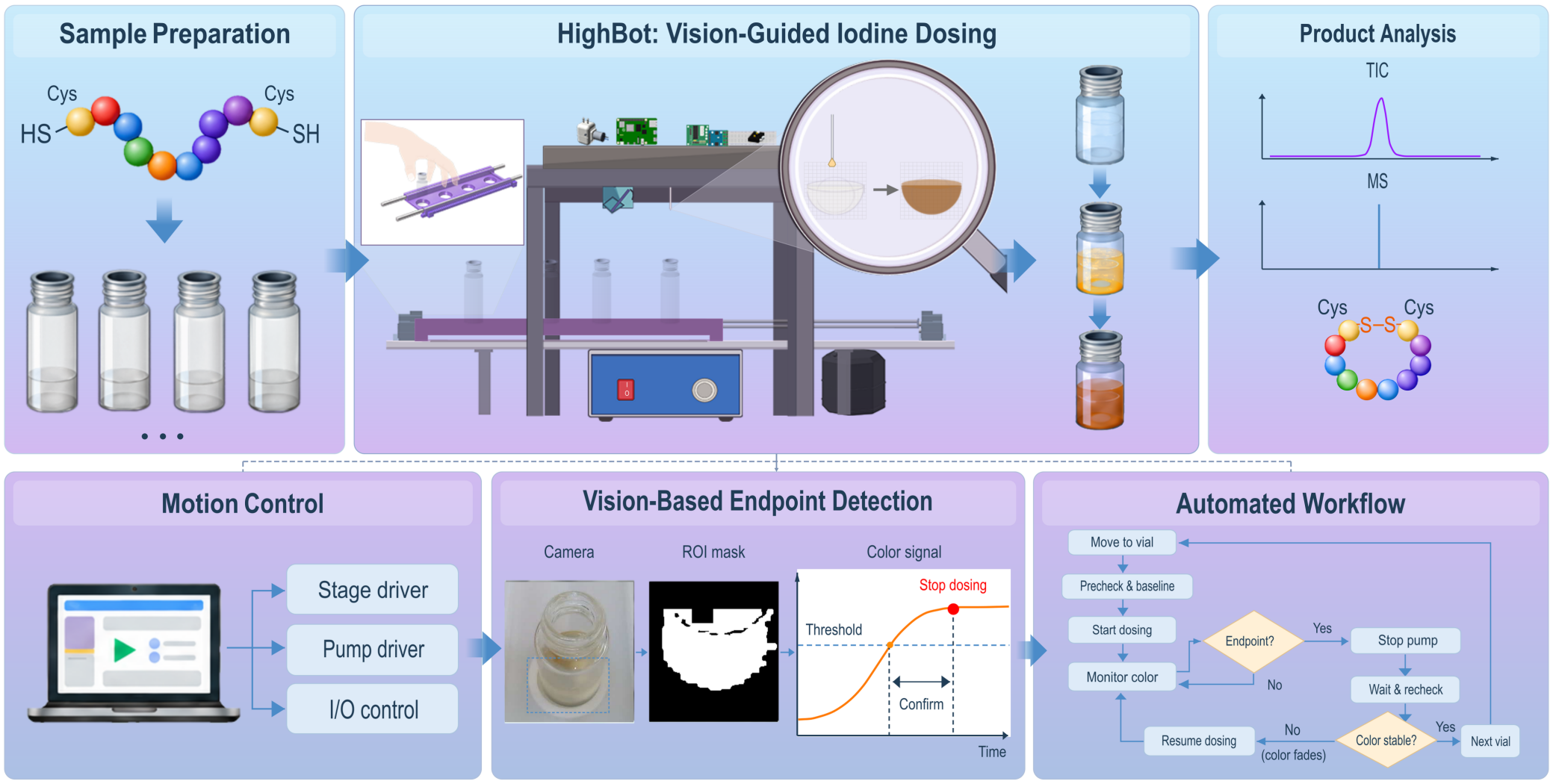
Overview of the HighBot workflow including sample preparation, vision-guided iodine dosing, product analysis, motion control, visual endpoint detection, and automated workflow scheduling.

## 2. Methods

### 2.1 Platform design

#### 2.1.1 Mechanical design

When dosing and checking multiple reaction vials in sequence, each vial must be imaged under the same viewing geometry and lighting. Moving the camera between vials can change the viewing angle and background reflections, while moving the dispensing needle can flex the tubing and dislodge droplets from the needle tip before dosing. HighBot therefore uses a linear stage with four vial holders to bring each vial in turn to a fixed station for reagent dispensing, magnetic stirring and image acquisition (Fig. 2). The fixed reaction station houses a dispensing needle, a USB Video Class (UVC) camera mounted at an oblique angle, and an 85-1 magnetic stirrer. A CJLP19-CA05D miniature pump draws iodine solution from a light-shielded reservoir and delivers it to the needle. A fixed crop of the camera image captures the lower portion of the solution and defines the region of interest (ROI) for color monitoring. Each vial moves through three states: queued, active and complete. Before a batch run, four vials containing linear peptide solutions are loaded onto the linear stage, which moves each vial in turn into the reaction station. For each vial, HighBot records a baseline image before dosing, adds iodine under magnetic stirring, then holds the vial under stirring and rechecks the solution color. If more iodine is needed, HighBot doses the vial again. The needle and camera remain stationary throughout, so droplets enter the vial at the same point and the camera images the same region during dosing and subsequent checks. Once HighBot confirms the endpoint, the stage automatically advances the next vial. After all four vials have been processed, the stage returns to the unloading position so the samples can be collected for further characterization.

**Fig. 2.**
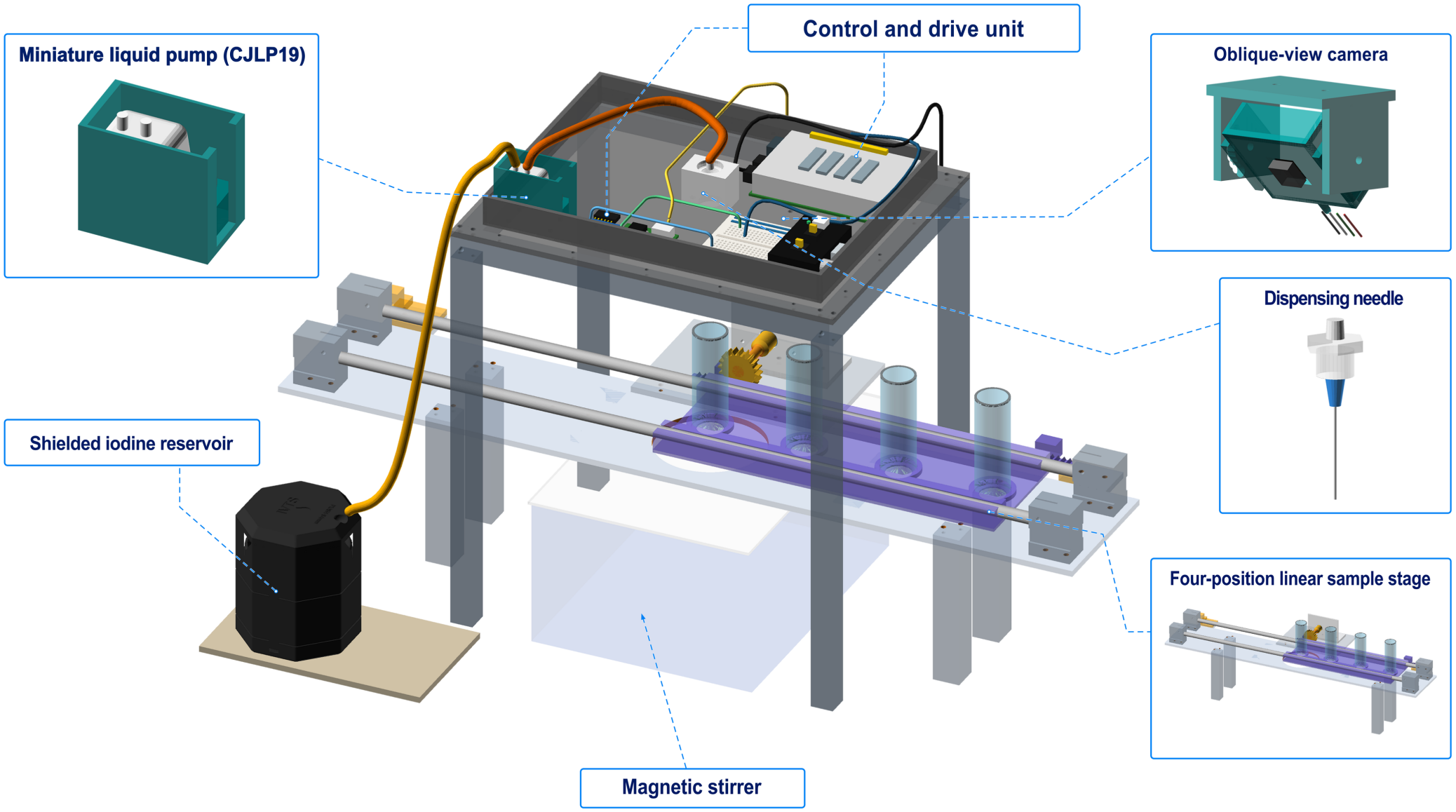
HighBot hardware layout. The dispensing needle, oblique-view camera, and magnetic stirrer form a fixed reaction station, while the four-position linear sample stage sequentially delivers each reaction vial into the station and the CJLP19-CA05D miniature liquid pump transfers iodine solution from a light-shielded reservoir to the needle.

Fabrication tolerances in the 3D-printed parts and backlash in the rack-and-pinion drive can affect how accurately the moving stage positions each vial. Motor step counts based on the nominal holder spacing in the CAD model can therefore leave a vial out of alignment with the fixed reaction station. To align all four vial holders with the station, we designed a linear stage that can be calibrated before a run (Fig. 3). A 28BYJ-48 stepper motor drives the stage through a rack and pinion, and two parallel metal shafts guide its motion. Whenever the stage reverses direction, the controller adds motor steps to take up backlash. Before a run, the operator aligns each vial holder with the fixed reaction station and saves the corresponding motor step position. During automated operation, the controller uses these calibrated positions to move each vial into place, correcting for offsets introduced during fabrication and assembly. The structural dimensions and motor step conversions are provided in Section S2 and Table S4 of the Supporting Information.

**Fig. 3.**
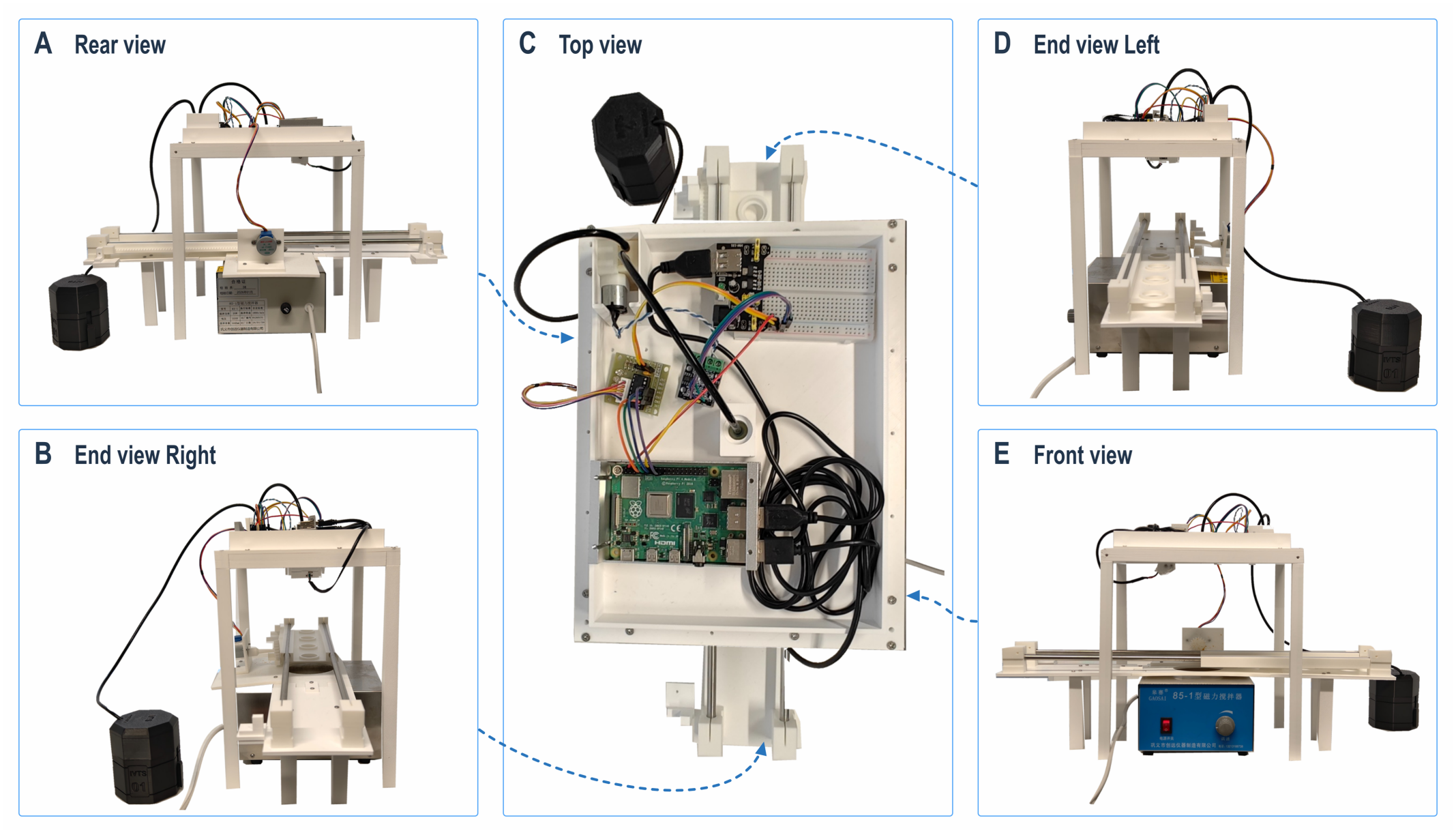
Physical assembly of HighBot. (A) Rear view, (B) right-end view, (C) top view of the control and drive unit, (D) left-end view, and (E) front view.

#### 2.1.2 Electronics and calibration

Automated dosing requires both synchronized actuation of sample-stage translation and pump switching and accurate accounting of the dispensed iodine volume in each round, yet standard laboratory automation retrofits rarely accommodate expensive inline micro-flowmeters within micro-fluidic lines. To achieve reliable actuation and volumetric accounting with minimal circuit complexity, the system employs a Raspberry Pi 4B to centrally control both the stepper motor and the miniature liquid pump, determining dispensed iodine volumes via pre-calibrated volumetric flow at a fixed duty cycle, as wired in Fig. 4. The Raspberry Pi drives the stepper motor through a ULN2003 driver module and the miniature liquid pump through an L9110S H-bridge driver module sharing a common electrical ground to ensure signal integrity. Following open-source dispensing pump calibration practices,^39^ the sample stage position during operation is converted from cumulative motor steps, whereas pump flow rate is regulated by a 100 Hz pulse-width modulation (PWM) signal output from general-purpose input/output (GPIO) pin BCM 23 with real-time on/off state feedback. At the 19% PWM duty cycle used in our experiments, triplicate volumetric flow calibrations were performed under light-shielded conditions using the actual working 0.1 mol/L iodine solution in acetonitrile. These calibrations yielded a measured mean flow rate of 0.207 ± 0.012 mL/min (where the uncertainty represents the sample standard deviation), enabling direct calculation and logging of dispensed iodine volumes from the calibrated flow rate and per-round pump-on durations (see Supporting Information Table S6 for calibration records).

**Fig. 4.**
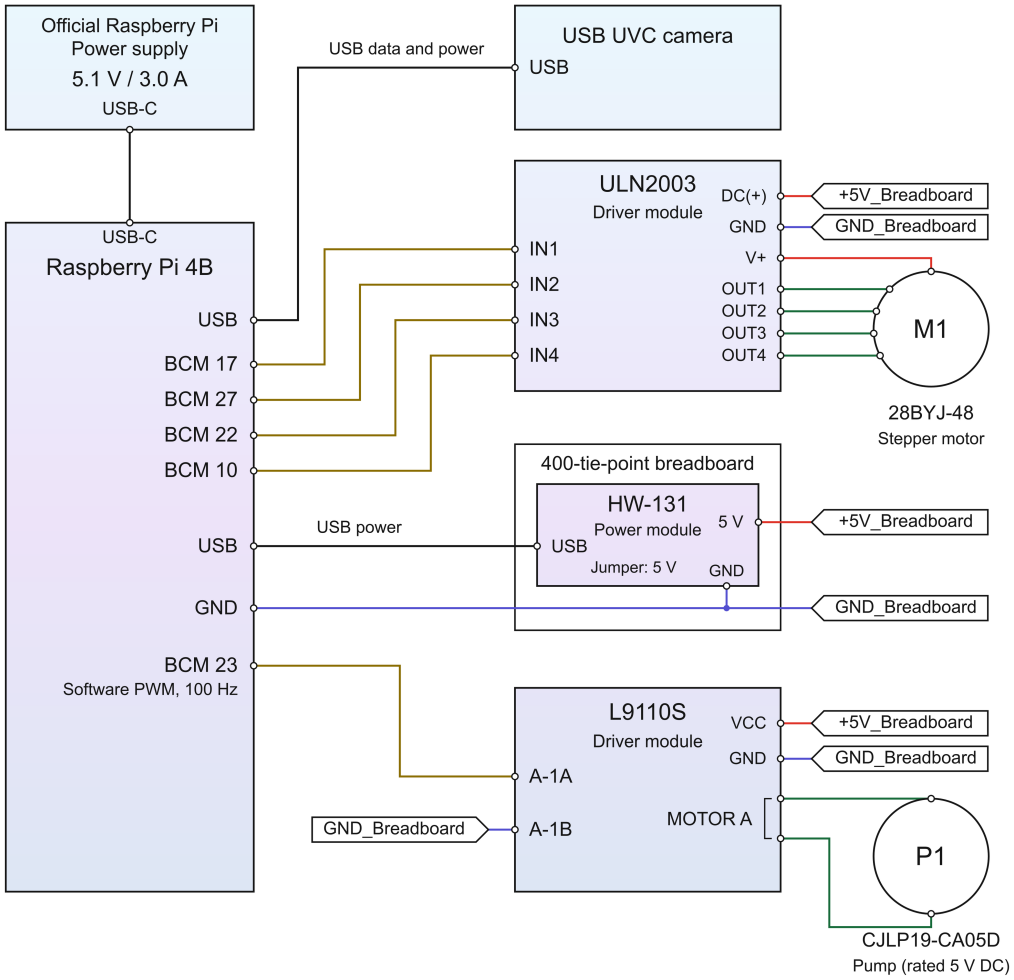
Electrical schematic. The Raspberry Pi drives the 28BYJ-48 stepper motor (M1) via a ULN2003 module and the CJLP19-CA05D miniature liquid pump (P1) via an L9110S module using a 100 Hz PWM signal on pin BCM 23. Pins follow BCM numbering and identical net labels denote shared electrical connections.

#### 2.1.3 Software and interface

The closed-loop dosing module must coordinate liquid-pump and sample-stage actuation while analyzing camera frames in real time. Coupling image processing, workflow logic, and hardware drivers inside a monolithic single-threaded program would delay pump-stop commands whenever single-frame computation time fluctuates, and would require refactoring the entire control script whenever endpoint criteria are adjusted, severely limiting system extensibility. To enable decoupled execution and flexible expansion across functional modules, we built the software architecture on ROS 2^40^ as independent communicating nodes orchestrated by a finite-state machine (FSM),^41^ with inter-node message flows illustrated in Fig. 5. During operation, the camera node continuously acquires and publishes image streams, the vision detection node evaluates ROI colorimetric metrics in real time to publish endpoint triggers and recheck observations, and the FSM coordinator node interprets these observations within the active workflow state to issue actuation commands to the pump and sample-stage driver nodes. By decoupling image perception, workflow scheduling, and hardware actuation, colorimetric criteria or state-transition logic can be tuned independently to match specific experimental requirements, substantially enhancing software extensibility.

**Fig. 5.**
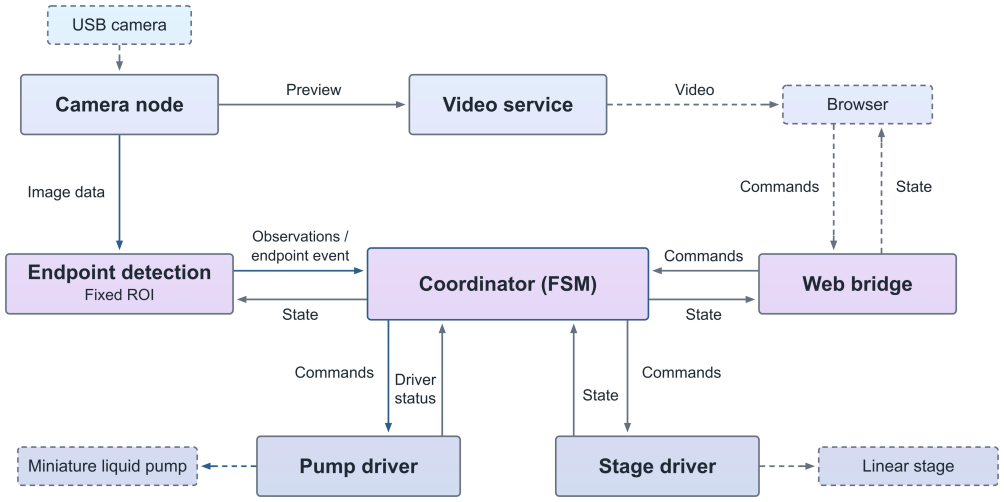
Software architecture. Solid boxes denote ROS 2 nodes or services, dashed boxes represent external hardware or user interfaces, and arrows indicate inter-node message flows. The FSM coordinator interprets endpoint triggers and recheck observations within the active workflow state to issue control commands to the liquid-pump and sample-stage driver nodes.

Once a vial enters the fixed reaction station, HighBot automatically dispenses iodine, detects the endpoint and rechecks the solution color. Before a batch, the operator must confirm vial loading, calibrate the four holder positions, prime the tubing and verify the camera’s region of interest (ROI). To make these steps easier to complete and less likely to be missed when running terminal scripts, we developed a browser-based interface that guides batch setup and displays run progress (Fig. 6).

**Fig. 6.**
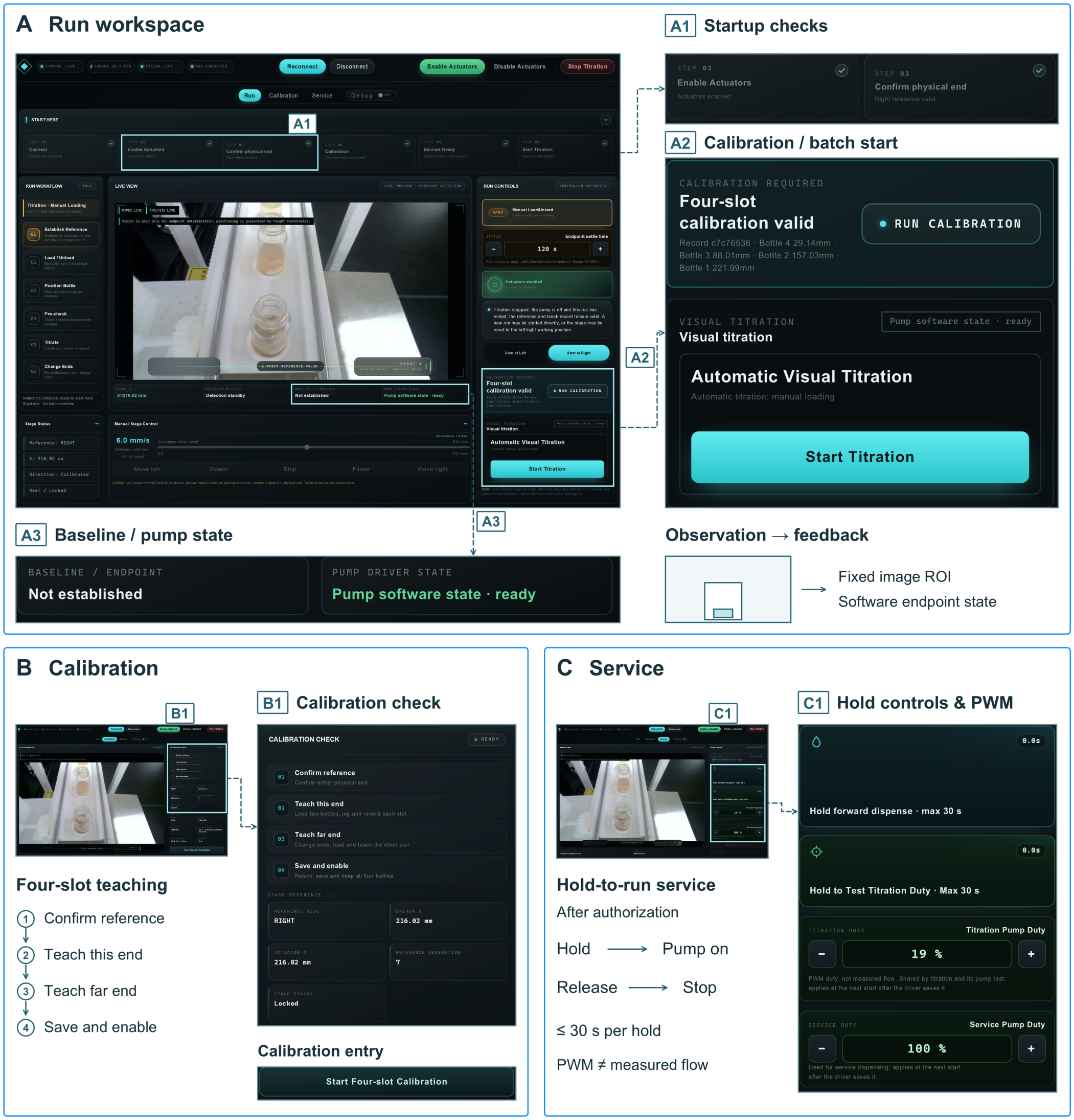
Interactive browser-based web interface. (A) Run monitoring panel, including pre-start checklist (A1), calibration status and batch launch (A2), and baseline/pump state telemetry (A3). (B) Four-holder position teach-calibration panel. (C) Fluidic maintenance and parameter configuration panel, providing hold-to-prime purging and PWM duty cycle configuration, where the PWM duty cycle represents a driver setting rather than a direct flow-rate readout.

The interface guides the operator through confirming vial loading, aligning each holder with the reaction station and saving its position, priming the tubing by holding down the prime button, and checking that the ROI is correctly positioned on the vial. The operator can also adjust the pump PWM duty cycle and the time the solution is stirred after dosing. Once the operator confirms the settings and starts the batch, a finite-state machine (FSM) coordinates endpoint detection, post-dosing stirring, color rechecks, redosing and vial changes. HighBot uses camera feedback to detect the endpoint and decide whether to add more iodine, while saving images, video and control events throughout the run.

### 2.2 Closed-loop cyclization and characterization

In iodine-mediated peptide oxidative cyclization, variations in glass-vial wall transmittance and ambient illumination create differences in initial background appearance across reaction vials prior to dosing. Upon entering the dosing phase, freshly added iodine droplets form transient local coloration near the impact point prior to complete homogenization. After single-round pump termination, the solution color may fade during continued stirring as residual slow-reacting peptide precursors continue to consume free iodine. Once the vision-guided closed-loop workflow concludes, the resulting product must also be independently verified at the molecular level to confirm formation of the target single-disulfide cyclic peptide.

Addressing the technical requirements of these four stages, HighBot divides the complete processing workflow of each reaction vial into four sequential phases: system preparation and baseline acquisition, spatiotemporal persistent visual endpoint detection, post-dosing stir-hold optical recheck with on-demand redosing, and offline LC–MS product verification.

#### 2.2.1 System preparation and baseline

Reaction vials exhibit inherent differences in glass wall transmittance, liquid meniscus height, and ambient reflections, while camera auto-exposure and auto-white-balance fluctuate slightly with scene brightness. Applying a uniform fixed absolute color threshold to trigger the endpoint while ignoring vial-to-vial background variations would readily introduce systematic endpoint detection bias due to initial baseline offsets. To align the initial reaction state across vials and suppress ambient background noise, our protocol combines standardized manual solution preparation with automated round-by-round baseline acquisition. First, the initial reactant stoichiometry is standardized by the operator prior to batch execution; second, the vision system automatically acquires a vial-specific colorimetric baseline immediately prior to each pumping round without requiring manual blank calibration. Specifically, solution preparation was performed at a room temperature of 20 °C. A 0.1 mol/L iodine stock solution was prepared in the light-shielded reservoir by dissolving 126.9 mg of elemental iodine in acetonitrile to a final volume of 5 mL. Each of the 4 reaction vials was charged with 5 mg of linear peptide containing two free cysteine thiols, 5 mL of deionized water, and a magnetic stir bar. The vials were placed into the 4 holders on the sample stage, the magnetic stirrer knob was set to approximately 50% of full scale, and fluidic line priming, holder coordinate verification, and the 19% pump PWM duty cycle setting were completed in the web interface. Upon clicking start to enter automated execution, the sample stage automatically indexes the target reaction vial into the fixed reaction station. Accounting for the influence of camera exposure settings^42^ and color-space conversion pipelines^43^ on pixel readouts, with auto-exposure, auto-white-balance, and continuous autofocus enabled, the system automatically captures 3 consecutive initial frames within the fixed image ROI prior to each pump start. It computes the initial colored pixel count on each frame using the same valid-domain mask extraction pipeline applied during active dosing, and locks the 3-frame median as the round-specific colored pixel baseline *P*_0_ and corresponding colorimetric area fraction baseline *f*_0_, referencing all subsequent colorimetric changes within that dosing round as relative increments above this baseline.

#### 2.2.2 Visual endpoint detection

During continuous magnetically stirred iodine dosing, droplets entering the aqueous phase form transient local yellowish-brown plumes near the entry point prior to homogenization, while the stirring vortex and specular reflections on the glass vial wall introduce localized color noise and surface-ripple glare. Terminating reagent addition upon a single threshold-crossing frame would render the system highly susceptible to premature false stops triggered by such transient local plumes or ripple reflections. To reliably distinguish localized transient artifacts from uniform bulk solution coloration, the vision detection node implements a spatial outlier-filtering strategy and establishes a joint endpoint criterion combining baseline-referenced colorimetric area increment,^44^ spatial distribution uniformity, and multi-frame temporal persistence, as illustrated in Fig. 7. In single-frame processing, the system first crops a fixed 181 × 121 pixel image ROI from the 400 × 400 pixel oblique camera view to define the reaction observation region *R* (total pixel count *N*_R_ = 21,901 pixels). It then applies Gaussian smoothing and converts the frame into the hue–saturation–value (HSV) color space to extract a binary iodine coloration mask *M* according to preset iodine chromophore thresholds. Simultaneously, to filter out spatial artifacts such as meniscus glare, vessel-wall specular highlights, or local shadows, the system partitions the reaction observation region *R* uniformly into a 6 × 6 grid, automatically rejects abnormally bright or dark outlier cells, and merges the remaining normal cells to form the valid observation domain *K*. On this basis, the system counts the valid colored pixels *P* where the color mask *M* intersects the valid observation domain *K* on each frame, and the colorimetric area fraction (*f*) is calculated as

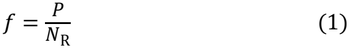

**Fig. 7.**
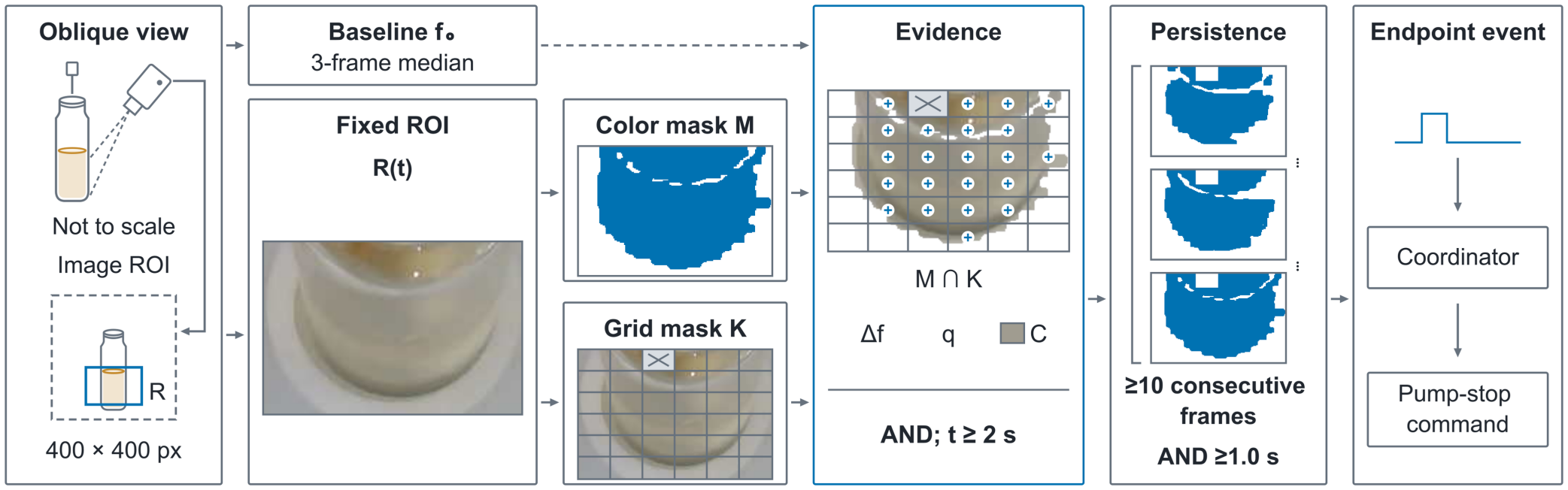
Image processing and decision workflow for visual endpoint detection. Within the fixed 181 × 121 pixel reaction observation region *R* of the 400 × 400 pixel oblique view, the system extracts the HSV iodine color mask *M* and the 6 × 6 grid brightness distribution in parallel, rejecting abnormally bright or dark outlier cells to form the valid observation domain *K*. The valid colored pixel count *P* and colorimetric area fraction *f* = *P*/*N*_R_ are computed from the intersection of *M* and *K* (with the 3-frame pre-dosing median baseline *f*_0_ obtained identically), yielding the baseline-referenced increment Δ*f* = max(0, *f* − *f*_0_), the positive-grid ratio *q*, and the valid-domain mean-color boolean criterion *C*. After at least 2.0 s of dosing in a round, single-frame thresholds on Δ*f, q*, and *C* must hold simultaneously and persist for at least 10 consecutive frames and at least 1.0 s before the FSM coordinator receives the endpoint event and issues a pump-stop command.

The 3-frame median pre-dosing baselines *P*_0_ and *f*_0_ described above are computed via the exact same procedure. The node also computes the positive-grid ratio *q*, defined as the proportion of kept cells in *K* whose colored pixel coverage reaches at least 50%, and evaluates whether the mean HSV color across *K* falls within the target yellow interval to yield the mean-color boolean criterion *C*. Concurrently, the baseline-referenced colored pixel increment (Δ*P*) and colorimetric area fraction increment (Δ*f*) are calculated as

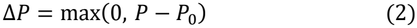

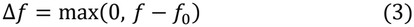

Accordingly, single-frame qualification requires three simultaneous conditions: a relative coloration increment satisfying Δ*f* ≥ 0.08 or Δ*P* ≥ 8000 pixels, a positive-grid ratio satisfying *q* ≥ 0.45, and a mean-color boolean criterion *C* = true. To further suppress early droplet fluctuations and unmixed plume interference, this joint single-frame condition is evaluated only after at least 2.0 s of active pumping in the current round, and must hold continuously for at least 10 consecutive frames and a duration of no less than 1.0 s before the vision detection node publishes an endpoint trigger event to stop the pump (see Supporting Information Section S3 and Table S5 for parameter settings).

#### 2.2.3 Post-dosing optical recheck and on-demand redosing

After visual endpoint detection triggers single-round pump termination as described above, differences in cyclization kinetics across peptide sequences mean that although solution coloration has persisted for over 1.0 s during active dosing, this signal merely reflects a slight local stoichiometric excess of free iodine under the current mixing state. During continued stirring after pump stop, unreacted linear peptide precursors remaining in slow-reacting systems continue to consume free iodine, gradually bleaching the yellow solution over tens of seconds and producing an apparent single-round false-positive endpoint. Consequently, a single pump stop represents only a pause in the current dosing round rather than final reaction completion for the vial; across the full titration workflow, slow-reacting samples may require multiple pump-stop and redosing cycles to reach a true stoichiometric endpoint. To automatically detect post-dosing slow-reaction color fading and replenish iodine on demand, the platform incorporates a mandatory post-dosing stir-hold and optical recheck phase after every pump stop.

Whenever the liquid pump halts, the magnetic stirrer continues stirring for 120 s to allow thorough mixing and reaction between dispensed iodine and residual peptide precursors;^45^ upon completion of the 120 s stir-hold window and a subsequent 1.2 s optical settling period, the vision detection node automatically initiates an optical recheck. Recognizing that solutions reaching the endpoint in a single round typically exhibit a pale-yellow hue whereas solutions undergoing multi-round redosing accumulate a significantly deeper background color, the system evaluates two ordered recheck paths: a standard absolute-coloration branch followed by a high-background baseline branch. The system first evaluates the standard absolute-coloration branch, declaring cyclization of the current vial complete if absolute coloration satisfies *f* ≥ 0.14 or *P* ≥ 8000 pixels, the positive-grid ratio satisfies *q* ≥ 0.45, and the valid-domain mean-color criterion *C* is true across 3 consecutive frames. If the standard absolute-coloration branch is not met, the system immediately evaluates the high-background baseline branch to accommodate deep-yellow background accumulation after multiple redosing rounds, sampling valid colored pixel counts across 3 consecutive frames and taking their median. If this 3-frame median strictly exceeds 18,000 pixels or an area fraction of 0.35 of the reaction observation region, the current vial is declared complete. Only when neither recheck branch is satisfied does the FSM coordinator lock this 3-frame median coloration value as the new baseline for the next dosing round and automatically trigger in-vial redosing. This closed-loop cycle repeats until recheck passes before indexing the sample stage to the next reaction vial (detailed recheck criteria and offline rule-replay verification methods are provided in Supporting Information Sections S3.4 and S5).

#### 2.2.4 Offline LC–MS product verification

Beyond the online vision-guided control loop, to independently verify at the molecular level whether automated dosing yielded the target single-disulfide cyclic peptides and to rule out side reactions such as intermolecular mispaired dimerization or amino acid side-chain over-oxidation, reaction mixtures were sampled immediately upon completion of the automated four-vial run for offline LC–MS verification. To faithfully capture the product distribution at the exact moment of visual recheck completion, aliquots were analyzed directly without chemical quenching, dilution, or filtration prior to injection (sample ID mapping is provided in Supporting Information Table S1). Analyses were performed on an ExionLC 30A ultra-high-performance liquid chromatograph coupled to an X500R quadrupole time-of-flight (QTOF) mass spectrometer operating in positive electrospray ionization mode^46^ at a spray voltage of +5500 V. Chromatographic separation was carried out on a Waters ACQUITY Premier HSS T3 column (2.1 × 100 mm, 1.8 µm particle size) eluted with 0.1% formic acid in water (mobile phase A) and 0.1% formic acid in acetonitrile (mobile phase B) at a flow rate of 0.3 mL/min following the gradient program in Supporting Information Table S2. Oxidative closure of two cysteine thiols on a linear peptide chain into an intramolecular disulfide bond eliminates two hydrogen atoms, reducing the molecular mass by approximately 2.0156 Da relative to the reduced linear precursor. Accordingly, we calculated the theoretical monoisotopic neutral molecular mass *M*_calc_ assuming a free N-terminus, an amidated C-terminus, and one intramolecular disulfide bond. The experimental mass-to-charge ratio (*m*/*z*) of multiply protonated quasi-molecular ion peaks is converted into the observed neutral molecular mass (*M*_obs_) as

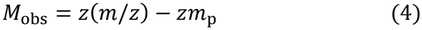

where *z* is the ion charge state and *m*_p_ = 1.007276 Da is the proton mass. Mass accuracy is evaluated from the parts-per-million (ppm) relative mass error (Δ*m*), calculated as

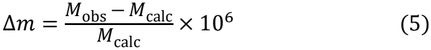

Detailed mass calculations for all peptide samples are provided in Supporting Information Section S6.

## 3. Results and discussion

### 3.1 Peptide cyclization validation

Across the continuous four-vial automated dosing run and subsequent product analyses, HighBot successfully executed dynamic endpoint detection, on-demand redosing, and cyclization verification. The temporal profiles of the colorimetric area fraction *f* across the four vials are shown in Fig. 8, round-by-round endpoint and recheck data are summarized in Table 1, and LC–MS characterization results for all six peptide samples are compiled in Table 2. As seen jointly from Fig. 8 and Table 1, the dynamic trajectory of the colorimetric area fraction *f* directly reflects the kinetic competition between dropwise iodine accumulation and oxidative consumption by peptide thiols. Within the orange pump-on intervals in Fig. 8, continuous iodine addition drives a rapid rise in *f* across all vials, triggering inverted-triangle endpoint events only after satisfying the temporal persistence threshold of 11–13 consecutive frames with coloration increments Δ*f* of 0.260–0.636 and positive-grid ratios *q* of 0.472–0.639, whereas single- or few-frame transient color spikes generated by unmixed droplets early in dosing are effectively filtered out. Upon entering the light-blue 120 s post-dosing stir-hold intervals in Fig. 8, different peptide sequences exhibit markedly divergent color-retention behaviors. Vials 3 and 2 maintain stable plateaus throughout the stir-hold window with stir-end *f* values remaining high at 0.721 and 0.612, completing cyclization in a single dosing round of 26.8 s and 21.9 s upon optical recheck.

**Table 1.** Endpoint detection and post-dosing optical recheck results across all iodine dosing rounds in the four-vial run.

| **Vial (Sample)** | **Round** | **Pump-on / s** | **Endpoint Δ*f*** | ***q*** | **Consec. frames** | **Stir-end *f*** | **Recheck outcome** |
|---|---|---|---|---|---|---|---|
| 3 (Sample 3) | 1 | 26.8 | 0.636 | 0.629 | 11 | 0.721 | Complete |
| 4 (Sample 4) | 1 | 17.1 | 0.476 | 0.472 | 11 | 0.000 | Re-dose |
| 4 (Sample 4) | 2 | 9.7 | 0.488 | 0.472 | 11 | 0.051 | Re-dose |
| 4 (Sample 4) | 3 | 6.2 | 0.477 | 0.500 | 12 | 0.431 | Complete |
| 2 (Sample 2) | 1 | 21.9 | 0.591 | 0.639 | 13 | 0.612 | Complete |
| 1 (Sample 1) | 1 | 18.3 | 0.547 | 0.528 | 11 | 0.331 | Re-dose |
| 1 (Sample 1) | 2 | 5.6 | 0.260 | 0.556 | 11 | 0.584 | Complete |

Note: Stir-end *f* is the median over the final 30 frames of the 120 s post-dosing stir-hold stage, used to summarize color retention rather than serving as the direct recheck decision value. Vial 3 Round 1, Vial 2 Round 1, and Vial 1 Round 2 satisfied the standard absolute-coloration branch, whereas Vial 4 Round 3 completed via the high-background baseline branch; Vial 1 corresponds to Sample 1. In Vial 1 Round 2, the baseline was *f*<sub>0</sub> = 0.307 and endpoint *f* reached 0.567, yielding Δ*f* = 0.260 (complete criteria in Supporting Information Section S3 and Table S9).

**Table 2.** LC–MS mass assignments of peptide samples following automated iodine dosing.

| **Sample** | **Sequence (N→C)** | **Residues** | **Observed *m*/*z* (Ion form)** | **Observed mass / Da** | **Theoretical mass / Da** | **Error / ppm** | **RT / min** |
|---|---|---|---|---|---|---|---|
| Sample 1 | CYIQNCPLG–NH<sub>2</sub> (Cys<sup>1</sup>–Cys<sup>6</sup>) | 9 | 1007.4437 ([M+H]<sup>+</sup>) | 1006.4364 | 1006.4365 | −0.03 | 4.783 |
| Sample 2 | IFCNKSMLMECWRI–NH<sub>2</sub> (Cys<sup>3</sup>–Cys<sup>11</sup>) | 14 | 590.9461 ([M+3H]<sup>3+</sup>) | 1769.8165 | 1769.8238 | −4.13 | 9.699 |
| Sample 3 | ATCIFDRRGRCFYI–NH<sub>2</sub> (Cys<sup>3</sup>–Cys<sup>11</sup>) | 14 | 573.2834 ([M+3H]<sup>3+</sup>) | 1716.8284 | 1716.8341 | −3.33 | 9.677 |
| Sample 4 | GFCQRSIPPICFPN–NH<sub>2</sub> (Cys<sup>3</sup>–Cys<sup>11</sup>) | 14 | 788.3798 ([M+2H]<sup>2+</sup>) | 1574.7450 | 1574.7486 | −2.27 | 9.707 |
| Sample 5 | CVLRFWKMGPAEFVRC–NH<sub>2</sub> (Cys<sup>1</sup>–Cys<sup>16</sup>) | 16 | 646.9915 ([M+3H]<sup>3+</sup>) | 1937.9527 | 1937.9579 | −2.70 | 9.701 |
| Sample 6 | CKNFSQSDSPC–NH<sub>2</sub> (Cys<sup>1</sup>–Cys<sup>11</sup>) | 11 | 606.7409 ([M+2H]<sup>2+</sup>) | 1211.4672 | 1211.4699 | −2.22 | 3.104 |

Note: Cys<sup>i</sup>–Cys<sup>j</sup> in parentheses after each sequence denotes the residue positions of the two cysteines forming the intramolecular disulfide bond; theoretical monoisotopic masses are calculated assuming a free N-terminus, a C-terminal amide, and one intramolecular disulfide bond.

**Fig. 8.**
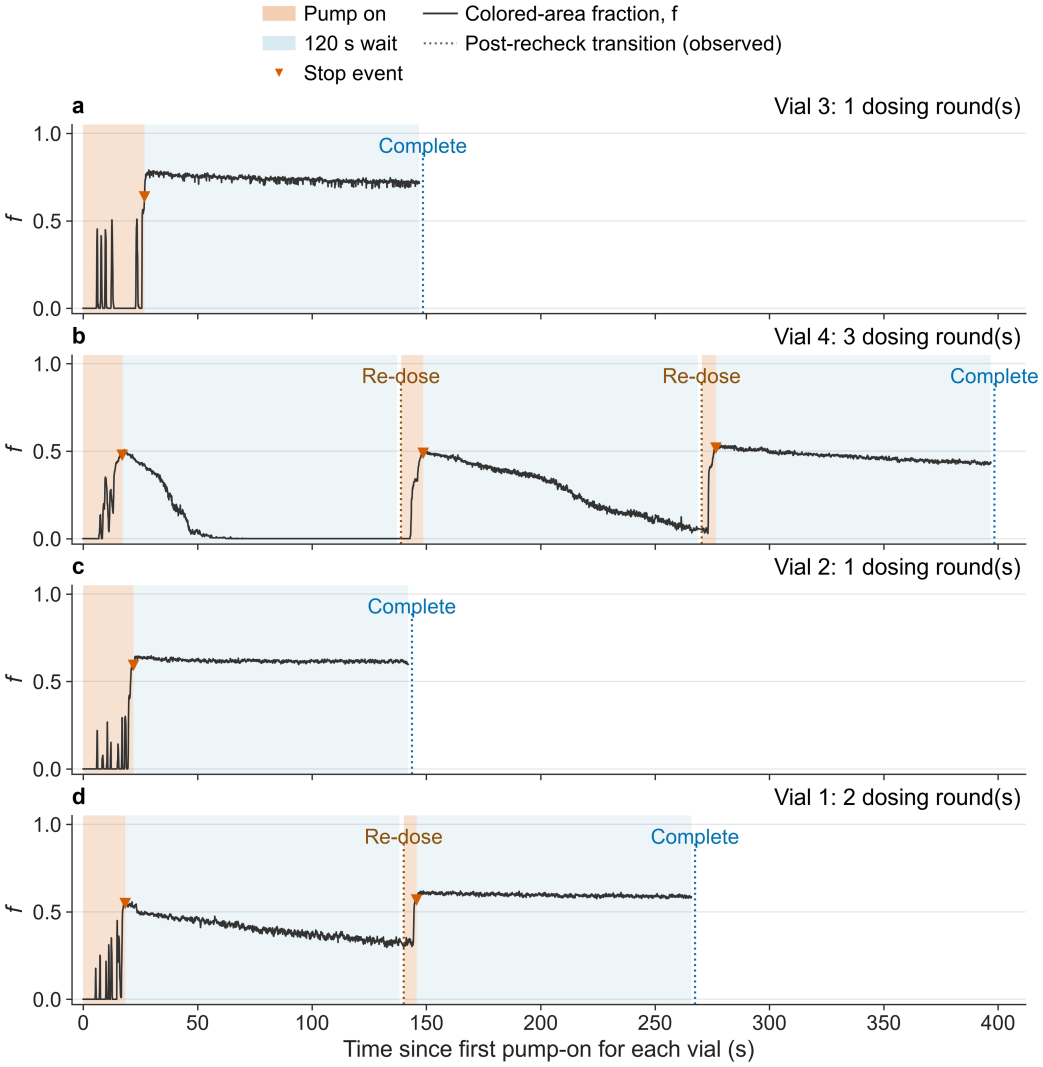
Colorimetric area fraction *f* profiles during the continuous four-vial run. Panels (a)– (d) correspond to Vials 3, 4, 2, and 1 in processing order. The horizontal axis shows elapsed time from the initial pump start of each vial; orange shading denotes active pump-on intervals, light-blue shading denotes 120 s post-dosing stir-hold intervals, inverted triangles mark persistent endpoint triggers, and vertical dashed lines indicate post-recheck state transitions (Re-dose vs. Complete).

In contrast, Vials 1 and 4 experience pronounced declines in *f* during the stir-hold period, reflecting moderate continuous consumption and rapid deep consumption of free iodine by residual slow-reacting precursors and automatically triggering 1 and 2 rounds of in-vial redosing, respectively. Comparing successive rounds of the redosed vials in Table 1 further reveals that as the reaction progresses, the pump-on duration of Vial 1 decreases sharply from 18.3 s in Round 1 to 5.6 s in Round 2 while stir-end *f* rises from 0.331 to 0.584. Similarly, the pump-on durations of Vial 4 decrease monotonically across 17.1 s, 9.7 s, and 6.2 s while stir-end *f* climbs across 0.000, 0.051, and 0.431 until passing recheck. This trend of decreasing dosing durations paired with increasing color retention demonstrates that uncyclized precursors are depleted incrementally on demand, allowing the closed-loop mechanism to approach the stoichiometric endpoint while avoiding single-shot over-dosing. On this basis, the LC–MS results in Table 2 further confirm the chemical validity of these visual endpoints at the molecular level. Samples 1–4 correspond to Vials 1–4 of the continuous four-vial run, whereas Samples 5 and 6 were processed outside the four-vial batch, with LC–MS spectra shown in Figs. 9 and 10 in the main text and Figs. S1–S4 in the Supporting Information. Across all six peptide samples spanning 9–16 amino acid residues and undergoing single- or multi-round dosing, experimental neutral molecular masses converted from observed quasi-molecular ions are approximately 2.0156 Da lower than their corresponding linear precursors, with relative mass errors strictly controlled within −4.13 to −0.03 ppm against theoretical single-disulfide cyclic peptides. This mutual corroboration among colorimetric trajectories, control parameters, and mass spectrometric assignments demonstrates that stable iodine coloration verified after a post-dosing stir-hold and optical recheck reliably corresponds to complete construction of an intramolecular disulfide bond, enabling HighBot to adaptively match sequence-dependent oxidative cyclization kinetics without requiring a pre-set fixed dosing volume. To examine how HighBot responds to color changes after dosing, we selected two representative peptides, Samples 1 and 4. Both showed pronounced color fading during continued stirring after the initial dose. HighBot responded with one round of redosing for Sample 1 and multiple rounds for Sample 4. For each sample, we report the reaction setup and overall control outcome, describe the changes observed during the run, and present the quantitative characterization results. We then discuss how reactivity varied with peptide sequence and what these findings suggest about the use of HighBot across different peptide substrates.

**Fig. 9.**
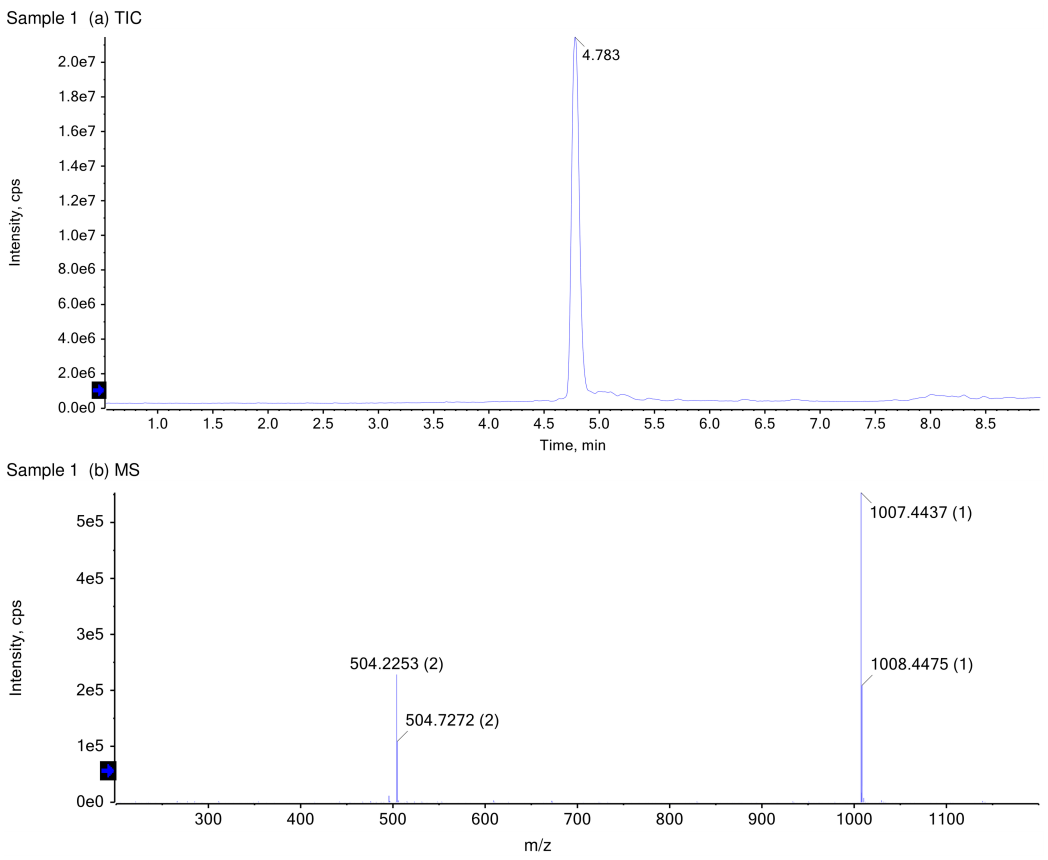
LC–MS spectra of Sample 1. (a) Total ion current (TIC) chromatogram; (b) mass spectrum (MS) averaged across the 4.816–4.839 min extraction window (chromatographic and MS conditions in Supporting Information Sections S1 and S6).

**Fig. 10.**
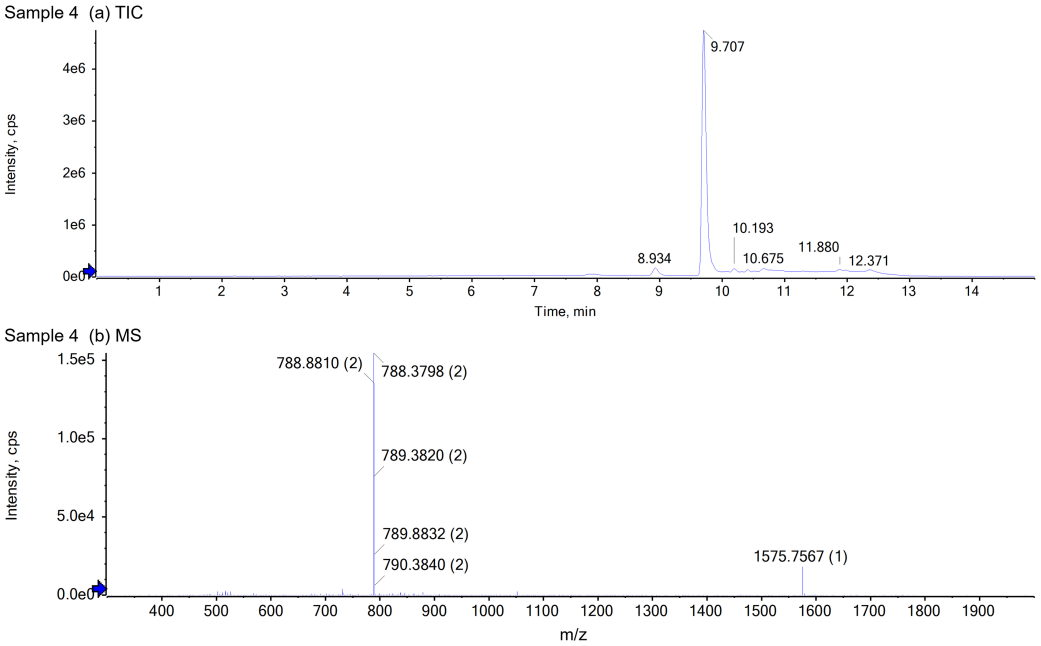
LC–MS spectra of Sample 4. (a) Total ion current (TIC) chromatogram; (b) mass spectrum (MS) across the 9.727–9.736 min extraction window, using the doubly protonated monoisotopic ion peak at *m*/*z* 788.3798 for molecular mass calculation (chromatographic and MS conditions in Supporting Information Sections S1 and S6).

#### 3.1.1 Single-round redosing cyclization

Sample 1, an oxytocin-sequence nonapeptide (CYIQNCPLG–NH_2_, Cys^1^–Cys^6^ disulfide), underwent one round of automated redosing in Vial 1. During the initial dose, the pale-yellow color persisted long enough to trigger pump shutoff. The color then gradually faded during continued stirring, consistent with residual reduced peptide consuming free iodine. At the post-dosing recheck, the solution failed the standard absolute-color criteria, and the baseline was below the threshold for the high-background branch. HighBot therefore started a second, shorter dose. The color persisted through the second stir-hold period and passed the standard absolute-color recheck, after which the stage advanced to the next vial.

Vial 1 contained 5 mg (4.958 µmol) of Sample 1. In Round 1, the pump stopped after 18.3 s, when the increase in colored area fraction reached Δ*f* = 0.547 and the positive-grid ratio reached *q* = 0.528 over 11 consecutive frames (1.085 s). By this point, 1.27 equivalents of iodine had been dispensed. After 120.0 s of continued stirring, the colored area fraction had fallen to *f* = 0.331. At the recheck decision frame, *f* = 0.307 and *q* = 0.306, and the mean-color criterion returned *C* = false, triggering redosing. Using the residual color (*f*_0_ = 0.307) as the new baseline, HighBot dosed for a further 5.6 s and reached the endpoint at *f* = 0.567 (Δ*f* = 0.260, *q* = 0.556) over 11 consecutive frames. The colored area fraction was *f* = 0.584 at the end of stirring. The solution passed the recheck at *f* = 0.592, *q* = 0.639 and *C* = true. Across both rounds, the pump ran for 23.9 s, corresponding to 82.36 µL of iodine solution (1.66 equivalents).

LC–MS analysis (Fig. 9) showed one major integrated peak in the total ion chromatogram at 4.783 min. The corresponding mass spectrum showed the protonated molecular ion [M+H]^+^ at *m*/*z* 1007.4437, giving an observed neutral mass of 1006.4364 Da. This mass is consistent with the theoretical monoisotopic mass of the target peptide containing a single disulfide bond (1006.4365 Da, relative mass error −0.03 ppm).^47^

#### 3.1.2 Multi-round redosing cyclization

Sample 4 was a 14-residue peptide (GFCQRSIPPICFPN–NH_2_, Cys^3^–Cys^11^ disulfide) that required two rounds of automated redosing in Vial 4. During Rounds 1 and 3, freshly added iodine droplets briefly produced local patches of color before mixing. The requirement for color to persist across consecutive frames prevented these transient changes from stopping the pump prematurely. After dosing stopped in each of the first two rounds, the yellow color faded almost completely during continued stirring, consistent with further iodine consumption as cyclization proceeded. Both rechecks failed, prompting HighBot to add more iodine to the same vial. After the third dosing round and a 120 s stir-hold period, the color persisted across the monitored region *R*, and the vial passed the recheck under the high-background baseline criterion.

Vial 4 contained 5 mg (3.171 µmol) of Sample 4. In Rounds 1 and 3, the color signal crossed the endpoint threshold for just one frame before the consecutive-frame count reset to zero. When the recorded data were replayed without the persistence requirement, the pump would have stopped 1.690 s earlier in Round 1 and 1.314 s earlier in Round 3. Under the full persistence rule, Round 1 halted after 17.1 s of pumping (1.86 equivalents of iodine) at Δ*f* = 0.476, *q* = 0.472, and 11 consecutive frames, after which the colorimetric area fraction *f* plummeted from 0.490 to 0.000 within 38.5 s of entering the post-dosing stir-hold phase. The system subsequently executed two supplementary dosing rounds lasting 9.7 s and 6.2 s (corresponding to only 57% and 36% of the first-round pump-on duration), where stir-end *f* after Round 2 still decayed to 0.051. After Round 3, by contrast, *f* declined only gradually from 0.524 to 0.431 at the end of the stir-hold window, yielding a 3-frame pre-baseline pixel median of 9341 (area fraction 0.427, exceeding the 0.35 threshold) to pass recheck after a three-round cumulative pump-on time of 33.0 s (113.70 µL of dispensed iodine solution, 3.59 equivalents).

As shown by the LC–MS characterization results in Fig. 10, the TIC chromatogram of Sample 4 exhibited a primary peak at a retention time of 9.707 min,^48^ and the corresponding mass spectrum displayed a doubly protonated quasi-molecular ion peak [M+2H]^2+^ at *m*/*z* 788.3798, giving an observed neutral molecular mass of 1574.7450 Da with a relative mass error of −2.27 ppm against the theoretical value of 1574.7486 Da.

#### 3.1.3 Sequence specificity and platform generality

Across the six peptides tested, the color changes during oxidative cyclization and the amount of iodine needed to reach a stable endpoint varied with peptide sequence. HighBot accommodated this variation using the same vision-guided feedback rules for all six peptides. Differences in peptide length, amino acid composition and conformation can influence how quickly the disulfide bond forms and how much iodine is consumed.^49^ For instance, the 14-residue peptides Sample 2 and Sample 3 in the same four-vial run maintained stir-end colorimetric area fractions *f* of 0.612 and 0.721 after single dosing rounds of 21.9 s and 26.8 s without requiring redosing, while four transient 1–4 frame coloration spikes during Vial 3 dosing were completely filtered out by the persistence rule to prevent premature termination by up to 20.690 s. In contrast, Sample 1 and Sample 4 experienced varying degrees of post-dosing color fading despite first-round iodine additions exceeding 1.0 theoretical stoichiometric equivalent, demonstrating that single-addition dosing at a fixed stoichiometric equivalent cannot accommodate all peptide sequences. Additionally, HighBot can adjust the iodine dose for each of the six peptides (9–16 residues) without a preset volume for each sequence. For each vial, HighBot detected the visual endpoint when the color change persisted across the monitored region, then continued stirring and rechecked the color to determine whether more iodine was needed. LC–MS analysis of all six samples gave molecular masses consistent with the expected cyclic peptides containing a single disulfide bond (relative mass errors within −4.13 to −0.03 ppm). At the same time, the system linked all 12,648 frame-level image records, 164 control events, and video logs from the four-vial run to individual mass spectrometric outcomes (see Supporting Information Figs. S1–S4 and Tables S7–S12 for detailed spectra and audit records), highlighting both the universal control capability and process traceability of the platform in multi-sequence peptide disulfide cyclization.

### 3.2 Platform performance and extensibility

#### 3.2.1 Programmable configuration

The modularity and programmable design of HighBot are organized across three decoupled configuration layers: liquid dispensing, visual perception, and workflow control. At the liquid-dispensing layer, operators can adjust the pump PWM duty cycle and teach custom stage-holder coordinates, requiring only a flow-rate recalibration when switching solvents or tubing. At the visual-perception layer, the image ROI cropping bounds, HSV color intervals, grid partitioning dimensions, baseline-referenced increment thresholds, and consecutive-frame and duration persistence parameters are encapsulated as independent ROS 2 node parameters that can be flexibly tuned via the web interface or launch configuration files according to target colorimetric features. At the workflow-control layer, post-dosing stir-hold durations and recheck/redosing logic are centrally managed by the FSM coordinator, with routine operating parameters interactively modifiable in the web interface. Consequently, routine threshold or timing adjustments require zero changes to the underlying source code, while deeper customizations, such as expanding the number of sample-stage holders or reconfiguring the workflow into single-endpoint termination or multi-stage programmed dosing, can be readily implemented by extending the open driver and state-machine nodes.

#### 3.2.2 Operational efficiency

We analyzed the runtime distribution of the continuous four-vial automated dosing experiment to quantitatively evaluate platform operational efficiency and identify directions for future optimization. The continuous four-vial automated run took 1105.6 s in total from launch to the vial-unloading state, including a 91.5 s operator pause at the start of the run to manually verify the image ROI field of view. Cumulative active pump-on dosing accounted for only 105.6 s, whereas the 7 post-dosing stir-hold intervals lasted 120.01–120.07 s each, totaling approximately 840 s or 76% of the overall runtime. Regarding inter-node communication latency, the response delay from publication of an endpoint event by the vision detection node to confirmed receipt of pump-stop state feedback ranged from 0.154 to 0.293 s (median 0.190 s), corresponding to ROS 2 message-passing and callback-scheduling overhead. This runtime breakdown indicates that single-batch turnaround time is currently dominated by the fixed 120 s post-dosing stir-hold observation window. Analogous to mobile robotic workflows that interleave operations across multiple reactors to compress equipment idle time,^50^ HighBot centers on a shared fixed reaction station across multiple vials to solve the dynamic verification problem of whether post-stop redosing is required, trading stir-hold waiting time for complete elimination of continuous human attendance. Future work could trigger redosing early based on real-time color decay rates during the stir-hold window to shorten unproductive waiting, or adopt parallel multi-vial stirring with staggered optical rechecks^51^ to further increase multi-sample throughput.

#### 3.2.3 Limitations and broader applicability

Synthesizing the image logs and flow calibration data from the peptide cyclization experiments above further clarifies the current operational boundaries of the platform and the requirements for extending it across chemical systems. In terms of optical perception, initial Round 1 baselines *f*_0_ across the four reaction vials ranged from 0.000 to 0.005, whereas residual coloration baselines *f*_0_ prior to Round 2 redosing rose to 0.051– 0.307, demonstrating that automatically acquiring a vial-specific baseline prior to each pumping round effectively adapts to background shifts across reaction stages. Nevertheless, the present visual criteria remain anchored to the fixed-station viewing geometry and the yellow chromophore of iodine solutions, meaning that color thresholds and recheck criteria should be re-verified if ambient illumination, vial dimensions, or camera exposure states change substantially. In terms of fluidic metering and endpoint characterization, triplicate calibrations with the iodine–acetonitrile working solution under light-shielded conditions yielded a relative standard deviation of 5.8% (0.207 ± 0.012 mL/min), which satisfies volumetric accounting from pump-on durations. However, switching to solvent systems with substantially different viscosities or surface tensions, or altering tubing and needle dimensions, requires recalibrating the flow rate with the actual working medium; moreover, passing the visual recheck signifies completion of the colorimetric control loop while final confirmation of product chemical structure still relies on offline LC–MS or chromatographic analysis. Within these operational boundaries, extending HighBot to acid–base indicator titrations, redox colorimetric assays, or inline flow colorimetry^52^ simply requires adjusting the HSV threshold window, spatial uniformity ratio, and persistence duration parameters in the web interface to match the target colorimetric transition. Operators can enable the post-dosing color recheck if the color gradually fades or returns to its initial state after reagent addition. The recheck can be skipped when the color remains stable. This lets the same feedback control scheme accommodate other reactions monitored by color.

## 4. Conclusions

HighBot combines programmable liquid dispensing with real-time image analysis to automate iodine dosing during peptide disulfide cyclization. During dosing, the system stops the pump when the color change extends across the monitored region and persists over consecutive frames. This prevents brief patches of color from newly added droplets from triggering an early stop. HighBot then continues stirring and rechecks the solution color, adding more iodine if it fades below the recheck criteria. For all six peptides tested, LC–MS gave molecular masses consistent with the expected cyclic products containing a single disulfide bond.

HighBot processes multiple vials in sequence without continuous operator attention and saves frame-by-frame images and control logs, so each LC–MS result can be traced back to the dosing and recheck history of its vial. Its modular design lets users adjust operating settings and modify the workflow, making it possible to adapt the same feedback approach to other reactions monitored by color.

## Author contributions

Jianbo Sun: Conceptualization, Methodology, Software, Investigation, Data curation, Visualization, Writing – original draft. Wentong Wang: Conceptualization, Methodology, Validation, Formal analysis, Visualization, Writing – original draft. Chengyun Zhang: Methodology, Validation, Formal analysis, Writing – review & editing. Kangnan Cao: Software, Investigation, Validation, Visualization. Jinlin Wang: Investigation, Resources, Data curation. Jisong Mo: Formal analysis, Validation, Writing – review & editing. Manjun Zhang: Investigation, Visualization, Writing – review & editing. Yaling Wu: Validation, Data curation, Writing – review & editing. Hongliang Duan: Conceptualization, Resources, Supervision, Project administration, Funding acquisition, Writing – review & editing.

## Conflicts of interest

There are no conflicts to declare.

## Data availability

The data supporting this article have been included as part of the Supporting Information. The ROS 2 control and analysis code, 3D CAD models, raw logs, frame-by-frame images, and videos are available at https://github.com/roscris/HighBot.

## Acknowledgements

This work was supported by the Macao Science and Technology Development Fund (Grant No. 0151/2024/RIA2) and the internal grant from Macao Polytechnic University (RP/FCA-07/2024).

## Notes

https://github.com/roscris/HighBot

### Competing Interest Statement

The authors have declared no competing interest.

## References

1 X. Ji, A. L. Nielsen and C. Heinis, Angew. Chem., Int. Ed., 2024, 63, e202308251.

2 C. S. Swenson, G. Mandava, D. M. Thomas and R. E. Moellering, Chem. Rev., 2024, 124, 13020–13093.

3 M. R. Arkin, Y. Tang and J. A. Wells, Chem. Biol., 2014, 21, 1102–1114.

4 T. R. White, C. M. Renzelman, A. C. Rand, T. Rezai, C. M. McEwen, V. M. Gelev, R. A. Turner, R. G. Linington, S. S. F. Leung, A. S. Kalgutkar, J. N. Bauman, Y. Zhang, S. Liras, D. A. Price, A. M. Mathiowetz, M. P. Jacobson and R. S. Lokey, Nat. Chem. Biol., 2011, 7, 810–817.

5 G. Bhardwaj, V. K. Mulligan, C. D. Bahl, J. M. Gilmore, P. J. Harvey, O. Cheneval, G. W. Buchko, S. V. S. R. K. Pulavarti, Q. Kaas, A. Eletsky, P.-S. Huang, W. A. Johnsen, P. J. Greisen, G. J. Rocklin, Y. Song, T. W. Linsky, A. Watkins, S. A. Rettie, X. Xu, L. P. Carter, R. Bonneau, J. M. Olson, E. Coutsias, C. E. Correnti, T. Szyperski, D. J. Craik and D. Baker, Nature, 2016, 538, 329–335.

6 S. A. Rettie, D. Juergens, V. Adebomi, Y. F. Bueso, Q. Zhao, A. N. Leveille, A. Liu, A. K. Bera, J. A. Wilms, A. Üffing, A. Kang, E. Brackenbrough, M. Lamb, S. R. Gerben, A. Murray, P. M. Levine, M. Schneider, V. Vasireddy, S. Ovchinnikov, O. H. Weiergräber, D. Willbold, J. A. Kritzer, J. D. Mougous, D. Baker, F. DiMaio and G. Bhardwaj, Nat. Chem. Biol., 2025, 21, 1948–1956.

7 P. Hosseinzadeh, G. Bhardwaj, V. K. Mulligan, M. D. Shortridge, T. W. Craven, F. Pardo-Avila, S. A. Rettie, D. E. Kim, D.-A. Silva, Y. M. Ibrahim, I. K. Webb, J. R. Cort, J. N. Adkins, G. Varani and D. Baker, Science, 2017, 358, 1461–1466.

8 H. Zhang and S. Chen, RSC Chem. Biol., 2022, 3, 18–31.

9 B. B. Carstens, J. Swedberg, G. Berecki, D. J. Adams, D. J. Craik and R. J. Clark, Pept. Sci., 2016, 106, 864–875.

10 A. D’Ercole, L. Pacini, G. Sabatino, M. Zini, F. Nuti, A. Ribecai, A. Paio, P. Rovero and A. M. Papini, Org. Process Res. Dev., 2021, 25, 2754–2771.

11 T. M. Postma and F. Albericio, RSC Adv., 2013, 3, 14277–14280.

12 X. Hou, X. Zhao, Y. Zhang, A. Han, S. Huo and S. Shen, Molecules, 2017, 22, 338.

13 J. Sun, C. Song, D. Ma, S. Shen and S. Huo, J. Org. Chem., 2021, 86, 4035–4044.

14 M. Muttenthaler, G. F. King, D. J. Adams and P. F. Alewood, Nat. Rev. Drug Discovery, 2021, 20, 309–325.

15 G. Tom, S. P. Schmid, S. G. Baird, Y. Cao, K. Darvish, H. Hao, S. Lo, S. Pablo-García, E. M. Rajaonson, M. Skreta, N. Yoshikawa, S. Corapi, G. D. Akkoc, F. Strieth-Kalthoff, M. Seifrid and A. Aspuru-Guzik, Chem. Rev., 2024, 124, 9633–9732.

16 S. Pilon, E. Savino, O. M. Bayley, M. Vanzella, M. Claros, P. Siasiaridis, J. Liu, F. Lukas, M. Damian, V. Tseliou, N. Intini, A. Slattery, J. SanJosé-Orduna, T. den Hartog, R. A. H. Peters, A. F. G. Gargano, F. G. Mutti and T. Noël, Nat. Synth., 2026, 5, 1552–1564.

17 T. Dai, S. Vijayakrishnan, F. T. Szczypiński, J.-F. Ayme, E. Simaei, T. Fellowes, R. Clowes, L. Kotopanov, C. E. Shields, Z. Zhou, J. W. Ward and A. I. Cooper, Nature, 2024, 635, 890–897.

18 K. Darvish, M. Skreta, Y. Zhao, N. Yoshikawa, S. Som, M. Bogdanovic, Y. Cao, H. Hao, H. Xu, A. Aspuru-Guzik, A. Garg and F. shkurti, Matter, 2025, 8, 101897.

19 S. Steiner, J. Wolf, S. Glatzel, A. Andreou, J. M. Granda, G. Keenan, T. Hinkley, G. Aragon-Camarasa, P. J. Kitson, D. Angelone and L. Cronin, Science, 2019, 363, eaav2211.

20 J. Zero, T. J. Tyler and L. Cronin, Nat. Commun., 2025, 16, 7322.

21 M. Buchhorn, G. D. Akkoc and D. Dworschak, Digital Discovery, 2025, 4, 2864–2875.

22 P. Dettinger, T. Kull, G. Arekatla, N. Ahmed, Y. Zhang, F. Schneiter, A. Wehling, D. Schirmacher, S. Kawamura, D. Loeffler and T. Schroeder, Nat. Commun., 2022, 13, 2999.

23 R. El-khawaldeh, M. Guy, F. Bork, N. Taherimakhsousi, K. N. Jones, J. M. Hawkins, L. Han, R. P. Pritchard, B. A. Cole, S. Monfette and J. E. Hein, Chem. Sci., 2024, 15, 1271–1282.

24 Y. Li, B. Dutta, Q. J. Yeow, R. Clowes, C. E. Boott and A. I. Cooper, Digital Discovery, 2025, 4, 1276–1283.

25 W. Zhu, H. Xie, X. Yue, N. Li, Z. Hu, B. Liu and J. Zhang, Microchem. J., 2025, 218, 115653.

26 C. Yan, M. Cowie, C. Howcutt, K. M. P. Wheelhouse, N. S. Hodnett, M. Kollie, M. Gildea, M. H. Goodfellow and M. Reid, Chem. Sci., 2023, 14, 5323–5331.

27 S. W. B. Tan, P. K. Naraharisetti, S. K. Chin and L. Y. Lee, J. Chem. Educ., 2020, 97, 850–854.

28 N. P. D. Boppana, R. Snow, P. S. Simone, G. L. Emmert and M. A. Brown, Analyst, 2023, 148, 2133–2140.

29 R. J. Spears, C. McMahon and V. Chudasama, Chem. Soc. Rev., 2021, 50, 11098–11155.

30 F. E. Morales-Vicente, L. A. Espinosa, E. Díaz-Pico, E. M. Martell, M. Gonzalez, G. Ojeda, L. J. González, A. Rodríguez, H. E. Garay, O. L. Franco, F. Rosenau, A. J. Otero-González and L. Ständker, Antibiotics, 2025, 14, 194.

31 K. M. B. Reddy, Y. B. Kumari, D. Mallikharjunasarma, K. Bulliraju, V. Sreelatha and K. Ananda, Int. J. Pept., 2012, 2012, 323907.

32 C. Yan, C. Fyfe, L. Minty, H. Barrington, C. Jamieson and M. Reid, Chem. Sci., 2023, 14, 11872–11880.

33 H. Barrington, A. Dickinson, J. McGuire, C. Yan and M. Reid, Org. Process Res. Dev., 2022, 26, 3073–3088.

34 B. Kamber, A. Hartmann, K. Eisler, B. Riniker, H. Rink, P. Sieber and W. Rittel, Helv. Chim. Acta, 1980, 63, 899–915.

35 P. Sieber, B. Kamber, B. Riniker and W. Rittel, Helv. Chim. Acta, 1980, 63, 2358–2363.

36 S. Zhang, F. Lin, M. A. Hossain, F. Shabanpoor, G. W. Tregear and J. D. Wade, Int. J. Pept. Res. Ther., 2008, 14, 301–305.

37 R. El-khawaldeh, R. Corkery, W. Zhang, N. Khan, K. Jakuba, M. Reish, K. Jones, M. Roy, S. Monfette and J. Hein, ChemRxiv, 2025, preprint, DOI: 10.26434/chemrxiv-2025-sxfvl-v2.

38 M. Li, R. D. Josephs, A. Daireaux, T. Choteau, S. Westwood, G. Martos, R. I. Wielgosz and H. Li, Anal. Bioanal. Chem., 2021, 413, 1861–1870.

39 B. Wijnen, E. J. Hunt, G. C. Anzalone and J. M. Pearce, PLoS One, 2014, 9, e107216.

40 S. Macenski, T. Foote, B. Gerkey, C. Lalancette and W. Woodall, Sci. Robot., 2022, 7, eabm6074.

41 D. Harel, Sci. Comput. Program., 1987, 8, 231–274.

42 O. Burggraaff, N. Schmidt, J. Zamorano, K. Pauly, S. Pascual, C. Tapia, E. Spyrakos and F. Snik, Opt. Express, 2019, 27, 19075–19101.

43 Y. Soda and E. Bakker, ACS Sens., 2019, 4, 3093–3101.

44 Y. Kosenkov and D. Kosenkov, J. Chem. Educ., 2021, 98, 4067–4073.

45 C. Fyfe, H. Barrington, C. M. Gordon and M. Reid, Org. Process Res. Dev., 2024, 28, 3661–3673.

46 J. B. Fenn, M. Mann, C. K. Meng, S. F. Wong and C. M. Whitehouse, Science, 1989, 246, 64–71.

47 D. M. Creasy and J. S. Cottrell, Proteomics, 2004, 4, 1534–1536.

48 S. Wang, P. Wu, M. Li, T. Huang, N. Shi, L. Feng and H. Li, J. Pharm. Biomed. Anal., 2022, 207, 114401.

49 P. Massonnet, J. R. N. Haler, G. Upert, M. Degueldre, D. Morsa, N. Smargiasso, G. Mourier, N. Gilles, L. Quinton and E. De Pauw, J. Am. Soc. Mass Spectrom., 2016, 27, 1637–1646.

50 E. J. Brass, S. Veeramani, Z. Zhou, H. Fakhruldeen, J. S. Manzano, R. Clowes, I. Akpinar, M. R. Ward, J. W. Ward and A. I. Cooper, Digital Discovery, 2026, 5, 1363–1371.

51 H. Barrington, T. J. D. McCabe, K. Donnachie, C. Fyfe, A. McFall, M. Gladkikh, J. McGuire, C. Yan and M. Reid, Angew. Chem., Int. Ed., 2025, 64, e202413395.

52 M. O’Brien, J. CO2 Util., 2017, 21, 580–588.

