## Supporting Information for "HighBot: a vision-guided automated platform for peptide disulfide cyclization"

[a] *Faculty of Applied Sciences, Macao Polytechnic University, Macao 999078, China. E-mail: hduan@mpu.edu.mo*


#### Table of Contents



- **Section S1. Materials and Methods ... 2**
  - S1.1 Reagents and Operating Conditions ... 2
  - S1.2 Sampling and Sample Numbering ... 2
  - S1.3 LC–MS Analytical Method ... 3
- **Section S2. HighBot System Design and Construction ... 4**
  - S2.1 Hardware Components and Electrical Connections ... 4
  - S2.2 Mechanical Dimensions and Step Conversion ... 4
  - S2.3 Control Software and Message Flow ... 5
- **Section S3. Visual Endpoint Detection and Post-Dosing Recheck Rules ... 5**
  - S3.1 Image Regions, Masks, and Decision Variables ... 5
  - S3.2 Baseline-Referenced Increment and Temporal Persistence Detection ... 7
  - S3.3 Vision and Control Parameters ... 8
  - S3.4 Post-Dosing Stir-Hold Optical Recheck and Redosing Permission ... 9
- **Section S4. Flow Calibration and Four-Vial Run Logs ... 11**
  - S4.1 Iodine Solution Flow-Rate Calibration ... 11
  - S4.2 Dispensed Iodine Volume and Stoichiometry Accounting ... 11
  - S4.3 Seven-Round Dosing and Stir-Hold Logs ... 12
  - S4.4 Frame-by-Frame Reconstruction of Post-Dosing Optical Rechecks ... 13
  - S4.5 Runtime Breakdown and Image Archiving ... 14
- **Section S5. Offline Rule Replay on Archived Run Logs ... 15**
  - S5.1 Temporal Persistence Rule Replay ... 15
  - S5.2 Transient Local Coloration Segments ... 16
  - S5.3 Decision Comparison Without Post-Dosing Optical Recheck ... 16
- **Section S6. LC–MS Characterization and Raw Spectra ... 16**
  - S6.1 Sample Composition and Mass Calculation ... 16
  - S6.2 TIC and MS Spectra of Samples 2, 3, 5, and 6 ... 17
- **Section S7. Data, Code, and Videos ... 20**

### Section S1. Materials and Methods

#### S1.1 Reagents and Operating Conditions

Prior to the experiment, 126.9 mg of elemental iodine ($I_2$) was accurately weighed, dissolved in acetonitrile, and brought to a final volume of 5 mL to prepare a 0.1 mol/L standard iodine solution stored in a light-shielded reservoir. Each of 4 reaction vials was charged with 5 mg of linear peptide sample, 5 mL of deionized water, and a magnetic stir bar, and placed sequentially into the 4 vial holders on the four-position linear sample stage; prior to iodine dosing, both cysteine residues in each peptide chain existed in the reduced free-thiol state. Reactions were carried out at a room temperature of 20 °C with the magnetic stirrer at the fixed reaction station set to approximately 50% of full scale. After fluidic line priming, four-holder coordinate teaching, and fixed image region-of-interest (ROI) field-of-view verification were completed in the interactive browser-based web interface, the miniature liquid pump was operated at a pulse-width modulation (PWM) frequency of 100 Hz and a duty cycle of 19%. After each round triggered spatiotemporal persistence-based colorimetric endpoint detection, the system maintained magnetic stirring at the fixed reaction station for 120 s before automatically executing an optical recheck of the reaction solution color.

#### S1.2 Sampling and Sample Numbering

Samples for liquid chromatography–mass spectrometry (LC–MS) characterization were collected immediately upon completion of the automated dosing workflow on HighBot. To faithfully reflect the reaction mixture composition at the moment visual recheck declared completion, no additional chemical quenching, dilution, or filtration was performed between dosing completion and analytical injection. Samples 1–4 correspond to Vials 1–4 of the continuous four-vial automated dosing experiment reported in the main text, whereas Samples 5 and 6 originate from independent experimental runs outside the four-vial batch. This sample correspondence is identical to Table 2 in the main text, and the LC–MS acquisition parameters and post-sampling handling of Sample 1 were kept identical to those of the other five peptide samples.

The correspondence between individual peptide samples and the continuous four-vial automated dosing run is summarized in Table S1.

**Table S1. Correspondence between sample IDs and the four-vial automated run**

| Sample ID | Correspondence to the continuous four-vial run |
| --- | --- |
| Sample 1 | Vial 1, single-round redosing |

| Sample ID | Correspondence to the continuous four-vial run |
| --- | --- |
| Sample 2 | Vial 2, single-round completion |
| Sample 3 | Vial 3, single-round completion |
| Sample 4 | Vial 4, two-round redosing |
| Sample 5 | Independent run outside the four-vial batch |
| Sample 6 | Independent run outside the four-vial batch |

#### S1.3 LC–MS Analytical Method

Sample characterization was performed on an ExionLC 30A ultra-high-performance liquid chromatograph coupled to an X500R quadrupole time-of-flight (QTOF) mass spectrometer acquiring data in positive electrospray ionization ($ESI^+$) mode. Liquid chromatographic separation employed a Waters ACQUITY Premier HSS T3 column (2.1 × 100 mm, 1.8 μm particle size). Mobile phase A consisted of 0.1% formic acid in water and mobile phase B consisted of 0.1% formic acid in acetonitrile, delivered at a constant flow rate of 0.3 mL/min according to the elution gradient in Table S2.

**Table S2. Liquid chromatography elution gradient**

| Time / min | Flow rate / (mL/min) | Mobile phase A / % | Mobile phase B / % |
| --- | --- | --- | --- |
| 0 | 0.3 | 90 | 10 |
| 1 | 0.3 | 90 | 10 |
| 6 | 0.3 | 80 | 20 |
| 8 | 0.3 | 80 | 20 |
| 9 | 0.3 | 20 | 80 |
| 11 | 0.3 | 20 | 80 |
| 11.1 | 0.3 | 90 | 10 |
| 15 | 0.3 | 90 | 10 |

As recorded in the mass spectrometry acquisition reports, the electrospray voltage was set to +5500 V, and both the nebulizer gas and auxiliary gas pressures of the ion source were set to 50 psi. The $MS^1$ scan range was set to a mass-to-charge ratio (m/z) of 300–2000 for Samples 2–6 and m/z 200–1200 for Sample 1. The spectral extraction time window for each sample is indicated in the caption of its corresponding spectrum; for Sample 1 shown in Fig. 9 of the main text, the extraction window was 4.816–4.839 min, the primary peak retention time in the total ion current (TIC) chromatogram was 4.783 min, and the spectral Gaussian smoothing width was set to 2.0 points.

Product mass assignments use the monoisotopic m/z and ion form annotated for the quasi-molecular ions in the original analysis reports, from which the observed neutral molecular masses and parts-per-million (ppm) relative mass errors were recalculated according to the formulas in Section S6.1.

#### Section S2. HighBot System Design and Construction

##### S2.1 Hardware Components and Electrical Connections

**Table S3. Primary hardware components and electrical connections**

| Module | Component / Specification | Connection or Function |
| --- | --- | --- |
| Main controller | Raspberry Pi 4B | Hosts FSM coordinator, vision detection, and hardware driver nodes |
| Dosing module | CJLP19-CA05D miniature liquid pump | Light-shielded reservoir → miniature pump → dispensing needle at fixed station |
| Pump driver | L9110S H-bridge module | GPIO BCM 23 (100 Hz PWM signal), A-1B grounded |
| Stage driver | 28BYJ-48 stepper motor + ULN2003 | GPIO BCM 17/27/22/10 → IN1/2/3/4 |
| Four-position sample stage | 4 vial holders, integrated rack, dual shafts | Parallel metal guide shafts (8 mm diameter) |
| Vision acquisition | USB UVC camera | Oblique-view imaging of reaction vial ROI at fixed station |
| Magnetic stirring | Model 85-1 magnetic stirrer | Co-located with dispensing needle and camera ROI at fixed station |
| Power distribution | 5.1 V / 3 A USB-C, HW-131 module | Nominal supply rating; shared common ground across drivers |

##### S2.2 Mechanical Dimensions and Step Conversion

**Table S4. Nominal mechanical geometry parameters and software coordinates**

| Parameter | Value |
| --- | --- |
| Sample stage body | Length 232 mm, width 82 mm, base thickness 2 mm |
| Vial holders | 4 holders, 64 mm center-to-center pitch, 23.4 mm inner diameter |
| Integrated gear rack | Length 260 mm (extending 14 mm beyond each end of stage) |
| Mechanical reference range | Software coordinate 0–240 mm |
| Automated working range | Software coordinate 24–216 mm |
| Nominal holder coordinates 1/2/3/4 | 216 / 152 / 88 / 24 mm |
| Backlash compensation | Default 2.00 mm (compensates reverse stepper motor steps only) |
| Direction convention | Facing the instrument, holders are numbered 1–4 from left to right (X increases rightward) |

Based on the stepper motor driving the pinion gear at 2048 steps per revolution paired with an 80 mm rack travel per revolution, the theoretical step density of the four-position linear sample stage is 25.6 steps/mm, corresponding to a nominal displacement of 0.0390625 mm per step; this value serves solely as a software coordinate conversion constant rather than representing empirical mechanical positioning accuracy. Because three-dimensional (3D) printed structural parts exhibit fabrication tolerances, the actual stopping positions of the reaction vials at the fixed reaction station during operation follow the empirical holder coordinates taught and saved prior to the experiment. Whenever the sample stage reverses direction, the driver first executes a preset number of reverse backlash-compensation steps to eliminate gear meshing play, and these compensation steps are excluded from the estimated stage displacement.

The coordinate origin of the 3D computer-aided design (CAD) model is defined at the mechanical assembly datum, whereas the coordinate origin of the control software is defined at the zero-travel limit of the sample stage.

##### S2.3 Control Software and Message Flow

Under the Robot Operating System 2 (ROS 2) software architecture, the camera node continuously acquires and publishes image streams, the vision detection node evaluates colorimetric metrics within the fixed image ROI (reaction observation region $R$) in real time and publishes endpoint trigger events and recheck observations, and the finite-state machine (FSM) coordinator node issues actuation commands to the liquid-pump and sample-stage driver nodes according to the active workflow phase. Complete visual criteria and state-transition rules are detailed in Section S3, and the corresponding control source code is provided in the accompanying data package.

The software environment recorded for the present experimental run was built on OpenCV 4.5.4 and NumPy 1.21.5; throughout operation, auto-exposure, auto-white-balance, continuous autofocus, and dynamic frame rate remained enabled on the USB video class (UVC) camera.

#### Section S3. Visual Endpoint Detection and Post-Dosing Recheck Rules

##### S3.1 Image Regions, Masks, and Decision Variables

The vision system requests an MJPG video stream at a resolution of $1280 \times 720$ pixels and a nominal frame rate of 30 frames/s from the UVC camera. From each raw frame, the program first crops a $400 \times 400$ pixel outer analysis window spanning horizontal pixel coordinates 350–749 and vertical pixel coordinates 288–687 in the source frame. Inside this outer window, a fixed $181 \times 121$ pixel image ROI is defined as the reaction observation region $R$ with a total pixel count $N_{\mathrm{R}} = 21{,}901$ pixels, corresponding to half-open source-image coordinate bounds (460, 519, 641, 640). Because USB cameras exhibit dynamic frame-rate fluctuations, all subsequent time-series analyses use the actual reception timestamp of each image frame rather than estimating elapsed time from the nominal frame rate.

Upon entering the vision detection node, the fixed reaction observation region $R$ is first denoised with a $5 \times 5$ Gaussian smoothing filter and converted into the 8-bit OpenCV hue–saturation–value (HSV) color space. Yellowish-brown pixels satisfying hue $H \leq 40$ or $H \geq 170$, saturation $S \geq 16$, and value $40 \leq V < 230$ are extracted and combined via set union with a dark-pixel mask satisfying $V \leq 60$, followed by a $5 \times 5$ morphological opening operation to remove isolated noise pixels and yield the final binary iodine coloration mask $M$. Here hue $H$ follows the 0–180 OpenCV scale, and all channel thresholds match the accompanying source-code implementation exactly.

To prevent spatial artifacts such as liquid meniscus glare, vessel-wall specular highlights, or local shadows from biasing coloration statistics, the program partitions the fixed reaction observation region $R$ uniformly into a $6 \times 6$ grid (36 cells) and computes the mean luminance ($Y$) of each cell from the raw blue ($B$), green ($G$), and red ($R$) channel averages as

$$Y = 0.2126R + 0.7152G + 0.0722B \tag{S1}$$

An absolute z-score filter is then applied across the 36 cell luminances, retaining only normal-brightness cells satisfying $|z| \leq 2.5$ (or retaining all 36 cells if the luminance standard deviation across all cells is less than $10^{-6}$). The pixel union of all kept normal cells forms the valid observation domain $K$, and the intersection of the binary iodine coloration mask $M$ with the valid observation domain $K$ defines the valid colored pixel set ($U$) as

$$U = M \cap K \tag{S2}$$

The total number of pixels in the valid colored pixel set $U$ is denoted as the valid colored pixel count $P = |U|$, and dividing $P$ by the total pixel count $N_{\mathrm{R}}$ of the reaction observation region yields the colorimetric area fraction ($f$) as

$$f = \frac{P}{N_{\mathrm{R}}} \tag{S3}$$

where the denominator is always fixed at $N_{\mathrm{R}} = 21{,}901$ pixels. Among the kept valid cells in $K$, any cell in which the fraction of pixels covered by the iodine coloration mask $M$ reaches or exceeds 0.50 is classified as a positive cell. The ratio of positive cells to the total number of kept valid cells is denoted as the positive-grid ratio $q$; if fewer than 9 valid cells (less than 25% of the 36 cells) are retained on the current frame, $q$ is set directly to 0 to prevent small-sample statistical distortion.

The valid-domain mean-color boolean criterion $C$ is evaluated directly over all raw pixels retained within the valid observation domain $K$, rather than being restricted to pixels covered by $M$ or $U$. The program computes the channel-wise mean across all raw pixels in $K$, casts the result to 8-bit unsigned integers, and converts it into HSV coordinates. If the converted mean value satisfies $V \leq 60$, criterion $C$ evaluates directly to true; otherwise, criterion $C$ evaluates to true if and only if the mean saturation satisfies $S \geq 16$, the mean value satisfies $40 \leq V < 230$, and the mean hue satisfies $H \leq 40$ or $H \geq 170$ simultaneously.

#### S3.2 Baseline-Referenced Increment and Temporal Persistence Detection

Prior to starting the pump in each dosing round, the system captures 3 consecutive valid initial frames within the fixed image ROI, computes the initial colored pixel count on each frame using the exact mask and valid-domain extraction pipeline described above, and locks their median as the pre-dosing colored pixel baseline $P_0$ for that round, with the corresponding colorimetric area fraction baseline ($f_0$) calculated as

$$f_0 = \frac{P_0}{N_{\mathrm{R}}} \tag{S4}$$

During active dosing, the baseline-referenced colored pixel increment ($\Delta P$) and colorimetric area fraction increment ($\Delta f$) of the current frame relative to the current round's baseline are calculated in real time as

$$\Delta P = \max(0, P - P_0) \tag{S5}$$

$$\Delta f = \max(0, f - f_0) \tag{S6}$$

The single-frame qualification criterion for reaching the colorimetric endpoint is defined as follows.

Single-frame qualification requires simultaneously satisfying an active pump-on dosing duration of at least 2.0 s in the current round, a relative coloration increment of $\Delta f \geq 0.08$ or $\Delta P \geq 8000$ pixels, a positive-grid ratio of $q \geq 0.45$, and a valid-domain mean-color boolean criterion $C$ = true.

To prevent transient local yellowish-brown plumes prior to homogenization or surface-ripple glare from triggering premature false stops, the system enforces a spatiotemporal persistence-based colorimetric endpoint detection mechanism: the vision detection node publishes an endpoint event message (/titration/done) if and only if the joint single-frame qualification condition holds continuously for at least 10 consecutive frames and persists for at least 1.0 s measured from the first positive frame of that uninterrupted streak. Whenever any intervening frame fails the joint condition, both the consecutive qualified frame counter and the persistence timer reset immediately to zero. The FSM coordinator responds to the endpoint event message only while in the active dosing state, immediately shutting off the liquid pump and transitioning into the post-dosing stir-hold state.

Converted against the total pixel count $N_R$ = 21,901 pixels of the fixed reaction observation region, the relative area fraction increment threshold $\Delta f \geq 0.08$ corresponds to approximately 1752.08 pixels. Because the source-code implementation combines the pixel increment threshold $\Delta P \geq 8000$ pixels and the area fraction increment threshold $\Delta f \geq 0.08$ via a logical OR operator, satisfying the lower threshold $\Delta f \geq 0.08$ suffices to meet the relative increment requirement in actual operation.

#### S3.3 Vision and Control Parameters

**Table S5. Key vision and control parameter configurations**

| Parameter / Program Key | Logged Value | Function |
| --- | --- | --- |
| endpoint_grid_rows/cols | 6 / 6 | Grid partitioning of fixed reaction observation region R |
| endpoint_grid_cell_fraction | 0.50 | Single-cell colored coverage threshold for a positive grid cell |
| endpoint_grid_min_cells_fraction | 0.45 | Positive-grid ratio q threshold |
| endpoint_zscore_thresh | 2.5 | Grid luminance outlier rejection z-score threshold |
| endpoint_min_kept_cells_fraction | 0.25 | Minimum fraction of kept cells required in valid domain K |
| endpoint_relative_increase_fraction | 0.08 | Relative colorimetric area fraction increment $\Delta f$ threshold |
| endpoint_relative_increase_pixels | 8000 px | Relative colored pixel increment $\Delta P$ threshold (logical OR with $\Delta f$) |
| endpoint_min_titration_seconds | 2.0 s | Minimum active pump-on dosing duration per round |
| endpoint_consecutive_frames | 10 | Consecutive qualified frame count threshold for temporal persistence |
| endpoint_persist_seconds | 1.0 s | Minimum persistence duration threshold for endpoint detection |
| pre_titration_baseline_frames | 3 | Number of initial baseline frames acquired prior to each pump start |
| inspection_settle_seconds | 1.2 s | Optical settling duration prior to post-dosing recheck |
| complete_confirm_frames | 3 | Consecutive confirmation frames for standard absolute-coloration branch |
| bottle_complete_dark_pixels/fraction | 8000 / 0.14 | Standard absolute-coloration branch thresholds (pixel count OR area fraction) |
| baseline_safety_limit_pixels/fraction | 18000 / 0.35 | High-background baseline branch thresholds (strictly greater, logical OR) |

| Parameter / Program Key | Logged Value | Function |
| --- | --- | --- |
| post_wait | 120 s | Post-dosing stir-hold duration window |
| pumpPWM | 100 Hz, 19% | Liquid-pump PWM frequency and operating duty cycle |

Table S5 summarizes the vision and control parameter configurations loaded during the continuous four-vial automated dosing run; the accompanying HSV color-channel thresholds are detailed in Section S3.1.

#### S3.4 Post-Dosing Stir-Hold Optical Recheck and Redosing Permission

After the liquid pump shuts off and the workflow transitions into the post-dosing stir-hold state (POST_WAIT), the magnetic stirrer continues stirring at the fixed reaction station for 120 s. Upon completion of the 120 s stir-hold window, the system transitions into the sample optical recheck state (INSPECT_SAMPLE) and first waits through a 1.2 s optical settling period during which no endpoint or pre-baseline decision metrics are accumulated. Once the settling period concludes, the vision detection node and FSM coordinator process each incoming valid frame sequentially through the following four steps.

Step 1: Standard absolute-coloration branch evaluation. This branch requires the current frame to simultaneously satisfy an absolute coloration of $P \geq 8000$ pixels or $f \geq 0.14$, a positive-grid ratio of $q \geq 0.45$, and a valid-domain mean-color boolean criterion $C$ = true. If this joint condition holds across 3 consecutive frames, the vision detection node publishes a vial-complete observation; if it fails across 3 consecutive frames, the node publishes an incomplete observation.

Step 2: Pre-dosing baseline sampling and high-background baseline branch evaluation. Provided that the standard absolute-coloration branch has not declared completion, to accommodate deep-yellow background accumulation after multiple redosing rounds, the program samples the valid colored pixel count $P$ across 3 consecutive valid frames and computes their median. If this 3-frame median strictly exceeds 18,000 pixels (or if the corresponding area fraction divided by $N_{\mathrm{R}}$ strictly exceeds 0.35), the system immediately triggers the high-background baseline branch and publishes a vial-complete observation without requiring $q$ or $C$ to simultaneously meet the standard branch thresholds. If the 3-frame median does not exceed this high-background threshold, the system locks it as the new baseline for the next in-vial redosing round and flags the baseline as ready.

Step 3: FSM coordinator decision. As soon as the coordinator receives a vial-complete observation, it terminates processing of the current reaction vial and commands the four-position linear sample stage to index to the next vial holder. If an incomplete observation is received, the coordinator waits until it has accumulated at least 3 new incomplete observations, confirmed that the new pre-dosing baseline is locked and ready, and verified normal vision-node heartbeat before permitting transition into the in-vial redosing state, re-verifying pump, camera, stage-lock, and web-interface control heartbeats prior to restarting the pump.

Step 4: Execution of the next in-vial redosing round. Upon entering the in-vial redosing state, the vision detection node activates the newly locked pre-dosing baseline while clearing the previous round's endpoint latch flag, consecutive qualified frame counter, and persistence timer. Once the spatiotemporal persistent endpoint criterion is satisfied again during redosing and triggers pump stop, the system similarly enters a 120 s post-dosing stir-hold window followed by a new optical recheck.

In the source-code execution order, the standard absolute-coloration branch takes precedence over pre-dosing baseline sampling. Consequently, whenever the reaction solution satisfies the standard absolute-coloration criteria across the first 3 valid frames of the recheck phase, the system declares completion directly via the standard absolute-coloration branch without entering the high-background baseline branch. As listed in Table S9, Vial 3 Round 1, Vial 2 Round 1, and Vial 1 Round 2 all completed via this standard path, whereas Vial 4 Round 3 exhibited spatial color metrics near the standard threshold boundary and completed via the high-background baseline branch because its 3-frame median baseline area fraction exceeded 0.35.

The stir-end colorimetric area fractions $f$ reported in Table 1 of the main text and Table S8 of this document represent the median over the final 30 frames of the 120 s post-dosing stir-hold window; they serve solely to summarize overall color retention at the end of the 120 s stir-hold period and do not incorporate the recheck-frame positive-grid ratio $q$ or mean-color criterion $C$. Accordingly, the definitive recheck outcome of each round follows the decision branch output by the complete code sequence in Table S9.

All recheck reconstructions presented herein are derived entirely from the frame-level image metrics and baseline samples archived in real time during the experimental run, without any secondary hardware actuation. Frames flagged as preview_only during the 120 s stir-hold window and the 1.2 s optical settling period are used exclusively for plotting continuous colorimetric trajectories and web-interface previews, and do not participate in real-time endpoint detection or recheck branch computation.

### Section S4. Flow Calibration and Four-Vial Run Logs

#### S4.1 Iodine Solution Flow-Rate Calibration

Prior to the formal dosing experiments, the volumetric flow rate of the miniature liquid pump was calibrated under light-shielded conditions by collecting the 0.1 mol/L iodine solution in acetonitrile in a 15 mL graduated cylinder (0.1 mL graduations). Operating the miniature liquid pump under the exact reaction settings (100 Hz PWM signal at 19% duty cycle on Raspberry Pi general-purpose input/output (GPIO) pin BCM 23), volumetric flow rates were calculated from three consecutive volume increments collected in the graduated cylinder and the actual pump-on durations fed back by the pump driver node, corresponding to raw calibration log IDs flow_continuous_003, 004, and 005.

**Table S6. Triplicate volumetric flow-rate calibration logs for the iodine solution**

| Log ID | Start → End / mL | Increment / mL | Duration / s | Flow rate / (mL/min) |
| --- | --- | --- | --- | --- |
| 003 | 3.0 → 5.0 | 2.0 | 599.993 | 0.2000 |
| 004 | 5.0 → 7.0 | 2.0 | 599.986 | 0.2000 |
| 005 | 7.0 → 9.2 | 2.2 | 599.990 | 0.2200 |

The volumetric flow rate ($Q_i$) of each calibration run was calculated as

$$Q_i = \frac{60 \Delta V_i}{t_i} \tag{S7}$$

where $\Delta V_i$ is the collected volume increment in mL and $t_i$ is the pump-on duration in s, yielding an arithmetic mean flow rate of 0.206670 mL/min across the triplicate measurements, a sample standard deviation (denominator $n - 1$) of 0.011547 mL/min, and a relative standard deviation of 5.59%. Rounded to significant figures in the main text, this is reported as 0.207 ± 0.012 mL/min (corresponding to approximately 5.8% when evaluated from the rounded mean and standard deviation). Because the three consecutive collections shared cumulative meniscus readings within the same graduated cylinder, reading errors between adjacent rounds are not strictly statistically independent.

#### S4.2 Dispensed Iodine Volume and Stoichiometry Accounting

The dispensed volume of iodine solution ($V_{\text{dose}}$) for each reaction vial was converted from the measured mean calibration flow rate ($Q_{\text{iodine}}$) and the cumulative pump-on duration ($t$) of each vial as

$$V_{\text{dose}} = \frac{Q_{\text{iodine}} \times t}{60} \tag{S8}$$

At the prepared standard iodine concentration of 0.1 mol/L, each 1 μL of dispensed solution introduces 0.1 μmol of molecular iodine ($I_2$). Each reaction vial was initially charged with 5 mg of linear peptide, whose molar amount was calculated from the theoretical monoisotopic molecular mass of the corresponding reduced linear precursor; the iodine equivalents listed in Table S7 represent the molar ratio of dispensed $I_2$ to the initial molar amount of linear peptide.

**Table S7. Peptide loading and dispensed iodine stoichiometry across reaction vials**

| Vial | Peptide / µmol | Total pump-on / s | Dispensed iodine / µL | Round 1 $I_2$ equiv. | Cumulative $I_2$ equiv. |
| --- | --- | --- | --- | --- | --- |
| 1 | 4.958 | 23.909 | 82.36 | 1.27 | 1.66 |
| 2 | 2.822 | 21.946 | 75.59 | 2.68 | 2.68 |
| 3 | 2.909 | 26.780 | 92.24 | 3.17 | 3.17 |
| 4 | 3.171 | 33.010 | 113.70 | 1.86 | 3.59 |

Across the continuous four-vial automated dosing experiment, the cumulative pump-on duration across all four vials was 105.646 s, corresponding to a total dispensed iodine volume of 363.90 µL based on the calibrated iodine flow rate; Vials 1–4 in Table S7 correspond sequentially to Samples 1–4.

#### S4.3 Seven-Round Dosing and Stir-Hold Logs

Archived under run ID iodine_full_001, the continuous four-vial automated dosing experiment sequentially indexed Vials 3, 4, 2, and 1 into the fixed reaction station according to the preset stage-holder order. During execution, Vial 1 automatically underwent 1 round of in-vial redosing, Vial 4 automatically underwent 2 rounds of in-vial redosing, and Vials 2 and 3 passed optical recheck directly after their first dosing round without redosing; in total, the 4 reaction vials triggered 7 spatiotemporal persistent endpoint events and all ultimately passed post-dosing optical recheck.

**Table S8. Raw logged metrics across all seven dosing and post-dosing stir-hold rounds**

| Vial / Round | Pump-on / s | $f_0$ | $\Delta f$ | $q$ | Consec. frames | Persist / s | Stir-hold / s |
| --- | --- | --- | --- | --- | --- | --- | --- |
| 3 / 1 | 26.780 | 0.0000 | 0.6360 | 0.6286 | 11 | 1.0072 | 120.033 |
| 4 / 1 | 17.097 | 0.0000 | 0.4764 | 0.4722 | 11 | 1.0788 | 120.070 |
| 4 / 2 | 9.700 | 0.0000 | 0.4876 | 0.4722 | 11 | 1.0329 | 120.032 |
| 4 / 3 | 6.213 | 0.0405 | 0.4766 | 0.5000 | 12 | 1.0774 | 120.056 |
| 2 / 1 | 21.946 | 0.0000 | 0.5913 | 0.6389 | 13 | 1.0868 | 120.056 |
| 1 / 1 | 18.340 | 0.0000 | 0.5472 | 0.5278 | 11 | 1.0848 | 120.014 |
| 1 / 2 | 5.569 | 0.3067 | 0.2603 | 0.5556 | 11 | 1.0914 | 120.038 |

Pump-on durations in Table S8 are taken from the active running state intervals reported by the liquid-pump driver node, whereas stir-hold durations are taken from the POST_WAIT state intervals of the FSM coordinator. To prevent state-transition frames delayed slightly by inter-node communication from contaminating the statistics, the final 30 frames used to compute stir-end colorimetric area fractions were filtered strictly within the coordinator's POST_WAIT interval using the frame timestamp processed_ros_time_ns. The relative coloration increment $\Delta f$, positive-grid ratio $q$, consecutive qualified frame count, and persistence duration reported in Table S8 are taken from the exact endpoint frame that triggered pump stop in each round. Because the pre-dosing baseline $f_0$ is resampled prior to each pump start (for instance, in Vial 1 Round 2 the residual coloration baseline prior to redosing was measured as $f_0 = 0.306744$ and the absolute colorimetric area fraction at the redosing endpoint reached $f = 0.567006$), the corresponding relative area fraction increment for that round is $\Delta f = 0.260262$.

##### S4.4 Frame-by-Frame Reconstruction of Post-Dosing Optical Rechecks

To trace the exact decision basis of the system after each post-dosing stir-hold window, Table S9 filters valid image records flagged for real-time processing (live_processing) after each transition from POST_WAIT into INSPECT_SAMPLE. It reconstructs the standard absolute-coloration branch evaluation, pre-dosing baseline sampling, and high-background baseline completion branch strictly following the source-code execution order detailed in Section S3, and cross-checks the result against the subsequent transition of the FSM coordinator into either in-vial redosing or sample-stage vial switching. The values of $f$, $q$, and $C$ listed in Table S9 are taken from the exact decision frame that first satisfied the corresponding recheck branch, rather than reusing the summary statistics from the end of the stir-hold window.

**Table S9. Decision branches and frame-record indices across the seven post-dosing optical rechecks**

| Vial / Round | Decision frame | $f$ | $q$ | $C$ | Branch / Outcome |
| --- | --- | --- | --- | --- | --- |
| 3 / 1 | 2966 | 0.7196 | 0.7500 | True | Standard absolute coloration, Complete |
| 4 / 1 | 4641 | 0.0000 | 0.0000 | False | Low coloration, redose after baseline ready, Re-dose |
| 4 / 2 | 6167 | 0.0405 | 0.0286 | False | Low coloration, redose after baseline ready, Re-dose |
| 4 / 3 | 7657 | 0.4272 | 0.4444 | False | High-background baseline, Complete |
| 2 / 1 | 9458 | 0.6083 | 0.6389 | True | Standard absolute coloration, Complete |
| 1 / 1 | 11157 | 0.3067 | 0.3056 | False | Low coloration, redose after baseline ready, Re-dose |
| 1 / 2 | 12635 | 0.5924 | 0.6389 | True | Standard absolute coloration, Complete |

The decision frame index in Table S9 corresponds to record_index in the raw archive file frames.jsonl, enabling exact frame localization during offline rule replay. Whereas the standard absolute-coloration branch requires the joint criterion to hold for 3 consecutive frames before triggering, the high-background baseline branch is evaluated directly from the median of the first 3 baseline pixel samples without requiring $q$ and $C$ on the current frame to simultaneously meet the standard branch thresholds. For rounds that triggered in-vial redosing, the decision frame listed in Table S9 corresponds to the record on which the new pre-dosing baseline first became ready; thereafter, the FSM coordinator also confirms receipt of at least 3 incomplete observations and passes hardware safety-interlock checks before restarting the pump.

Taking Vial 4 Round 3 recheck as an example, the 3 baseline colored pixel samples acquired sequentially during the optical recheck phase were 9230, 9341, and 9357 pixels; dividing their median (9341 pixels) by $N_{\mathrm{R}} = 21{,}901$ pixels yields a baseline area fraction $f_0$ of 0.426510, which exceeds the 0.35 high-background baseline threshold and therefore declares completion directly via the high-background baseline branch. Because the positive-grid ratio at that decision frame was $q = 0.444444$ and the mean-color criterion $C$ was false, the vial would not have passed recheck under the joint standard absolute-coloration criteria in the absence of the high-background baseline branch. By contrast, during Vial 1 Round 1 recheck, the 3-frame median baseline pixel count was 6718 pixels (corresponding to an area fraction $f_0 = 0.306744$), which neither reached the 0.35 high-background threshold nor satisfied the joint standard absolute-coloration criteria, prompting the system to transition smoothly into Round 2 in-vial redosing.

#### S4.5 Runtime Breakdown and Image Archiving

The continuous four-vial automated dosing run took 1105.576 s in total from system launch to completion of all vials and return to the unloading state, which includes a 91.533 s initial operator pause in the interactive web interface to manually verify the fixed image ROI position. Across all 7 endpoint detection events, the response latency from publication of the endpoint event message by the vision detection node to confirmed receipt of the pump-off state ranged from 0.154 to 0.293 s (median 0.190 s); this value reflects inter-node message passing and callback scheduling overhead in ROS 2 rather than the physical droplet detachment delay at the needle tip.

The archived dataset for this run preserves all 12,648 frame-level image metric records and 164 system control events, encompassing every image message received by the vision detection node during execution. Analysis of source timestamps across adjacent frames shows a maximum inter-frame interval of 406.999 ms, with 19 inter-frame intervals exceeding 250 ms across the entire run. These timestamps are assigned by the camera publishing node at the moment of frame capture and do not represent hardware sensor exposure durations.

#### Section S5. Offline Rule Replay on Archived Run Logs

##### S5.1 Temporal Persistence Rule Replay

Offline rule replay strictly fixes the archived frame-by-frame image metrics and timestamp sequence from the experimental run, neither altering the physicochemical course of the original experiment nor generating synthetic reaction outcomes. The replay script evaluates endpoint criteria frame by frame in chronological order and immediately resets the consecutive qualified frame counter and persistence timer whenever a frame fails the joint single-frame criterion, where the complete spatiotemporal persistent endpoint detection rule requires the single-frame condition to hold continuously for at least 10 consecutive frames and at least 1.0 s.

**Table S10. Offline replay comparison between the full temporal persistence rule and single-frame thresholding without persistence**

| Vial / Round | Full-rule index | Online endpoint index | Non-persistent first index | Premature advance / s |
| --- | --- | --- | --- | --- |
| 3 / 1 | 1579 | 1579 | 1370 | 20.690 |
| 4 / 1 | 3227 | 3227 | 3212 | 1.690 |
| 4 / 2 | 4742 | 4742 | 4732 | 1.033 |
| 4 / 3 | 6228 | 6228 | 6215 | 1.314 |
| 2 / 1 | 8057 | 8057 | 8045 | 1.087 |
| 1 / 1 | 9725 | 9725 | 9715 | 1.085 |
| 1 / 2 | 11213 | 11213 | 11203 | 1.091 |

Replay results confirm that the 7 endpoint record indices (record_index) reconstructed under the full persistence rule match the 7 online endpoints triggered during actual execution with 100% identity. When the temporal persistence constraints (10 consecutive frames and 1.0 s duration) are removed in offline replay (retaining only the 2.0 s minimum dosing duration alongside the single-frame relative increment, spatial uniformity, and mean-color criteria), the first threshold-crossing trigger in each round occurs 1.033–20.690 s earlier than the actual online endpoint. Notably, in Vial 3 Round 1, Vial 4 Round 1, and Vial 4 Round 3, these non-persistent triggers fall directly inside transient local coloration spikes caused by unmixed droplets mid-dosing, whereas in the remaining 4 rounds they fall on the initial frame of the final sustained coloration streak.

#### S5.2 Transient Local Coloration Segments

**Table S11. Six transient local coloration segments rejected by the temporal persistence rule**

| Vial / Round | Start record index | End record index | Frame count |
| --- | --- | --- | --- |
| 3 / 1 | 1370 | 1370 | 1 |
| 3 / 1 | 1405 | 1405 | 1 |
| 3 / 1 | 1433 | 1434 | 2 |
| 3 / 1 | 1544 | 1547 | 4 |
| 4 / 1 | 3212 | 3212 | 1 |
| 4 / 3 | 6215 | 6215 | 1 |

#### S5.3 Decision Comparison Without Post-Dosing Optical Recheck

If the spatiotemporal persistent endpoint detection rule is retained in offline analysis but the 120 s post-dosing stir-hold and optical recheck module is omitted (treating the first persistent endpoint trigger of each reaction vial as final reaction completion), the workflow would skip Round 2 redosing of Vial 1 as well as Round 2 and Round 3 redosing of Vial 4. This comparison directly illustrates the corrective role of the post-dosing stir-hold and optical recheck mechanism in closed-loop decision-making; because offline replay cannot alter a solution reaction that has already taken place, no extrapolated assumptions are made regarding the hypothetical chemical composition had dosing been terminated prematurely.

### Section S6. LC–MS Characterization and Raw Spectra

#### S6.1 Sample Composition and Mass Calculation

For all six peptide samples examined in this study, the neutral chemical composition of the target cyclic peptide is calculated assuming a free N-terminus, a C-terminal amide modification, and oxidation of two intrachain cysteine residues into one intramolecular disulfide bond. When two free thiol groups on a reduced linear peptide undergo oxidative dehydrogenation to close an intramolecular disulfide bridge, the molecular formula loses exactly two hydrogen atoms; theoretical monoisotopic masses are calculated consistently under the free N-terminus convention.

**Table S12. Neutral chemical compositions and theoretical monoisotopic masses of the six target single-disulfide cyclic peptides**

| Sample | Sequence (N→C, all –$NH_2$) | Molecular formula | Theoretical monoisotopic mass / Da |
| --- | --- | --- | --- |
| Sample 1 | CYIQNCPLG ($Cys^{1}$–$Cys^{6}$) | $C_{43}H_{66}N_{12}O_{12}S_2$ | 1006.4365 |
| Sample 2 | IFCNKSMLMECWRI ($Cys^{3}$–$Cys^{11}$) | $C_{78}H_{123}N_{21}O_{18}S_4$ | 1769.8238 |
| Sample 3 | ATCIFDRRGRCFYI ($Cys^{3}$–$Cys^{11}$) | $C_{76}H_{116}N_{24}O_{18}S_2$ | 1716.8341 |
| Sample 4 | GFCQRSIPPICFPN ($Cys^{3}$–$Cys^{11}$) | $C_{71}H_{106}N_{20}O_{17}S_2$ | 1574.7486 |
| Sample 5 | CVLRFWKMGPAEFVRC ($Cys^{1}$–$Cys^{16}$) | $C_{89}H_{135}N_{25}O_{18}S_3$ | 1937.9579 |
| Sample 6 | CKNFSQSDSPC ($Cys^{1}$–$Cys^{11}$) | $C_{48}H_{73}N_{15}O_{18}S_2$ | 1211.4699 |

Theoretical monoisotopic molecular masses are calculated using standard monoisotopic atomic mass constants: $^{12}C$ = 12 Da, $^{1}H$ = 1.00782503223 Da, $^{14}N$ = 14.00307400443 Da, $^{16}O$ = 15.99491461957 Da, $^{32}S$ = 31.9720711744 Da, and proton mass $m_{\mathrm{p}}$ = 1.007276466621 Da.

For a multiply protonated quasi-molecular ion $[M+zH]^{z+}$ carrying $z$ positive charges measured in positive electrospray ionization mode, the observed neutral molecular mass ($M_{\mathrm{obs}}$) is converted as

$$M_{\mathrm{obs}} = z(m/z) - zm_{\mathrm{p}} \tag{S9}$$

and the parts-per-million (ppm) relative mass error ($\Delta m$) is calculated as

$$\Delta m = \frac{M_{\mathrm{obs}} - M_{\mathrm{calc}}}{M_{\mathrm{calc}}} \times 10^6 \tag{S10}$$

Full unrounded floating-point precision is retained throughout intermediate calculations, and the observed $m/z$, ion form, and mass error of each sample are compiled in Table 2 of the main text.

In the mass spectrum of Sample 4, neutral mass calculation uses the doubly protonated monoisotopic quasi-molecular ion peak $[M+2H]^{2+}$ at m/z 788.3798, whereas the adjacent peak at m/z 788.8810 corresponds to its $^{13}C$ isotopologue peak. All mass assignments follow the target quasi-molecular ions annotated in the original analytical reports.

#### S6.2 TIC and MS Spectra of Samples 2, 3, 5, and 6

Supporting Information Figs. S1–S4 present the LC–MS characterization spectra of Sample 2, Sample 3, Sample 5, and Sample 6 sequentially; the corresponding spectra of representative Sample 1 and Sample 4 are presented in Fig. 9 and Fig. 10 of the main text.

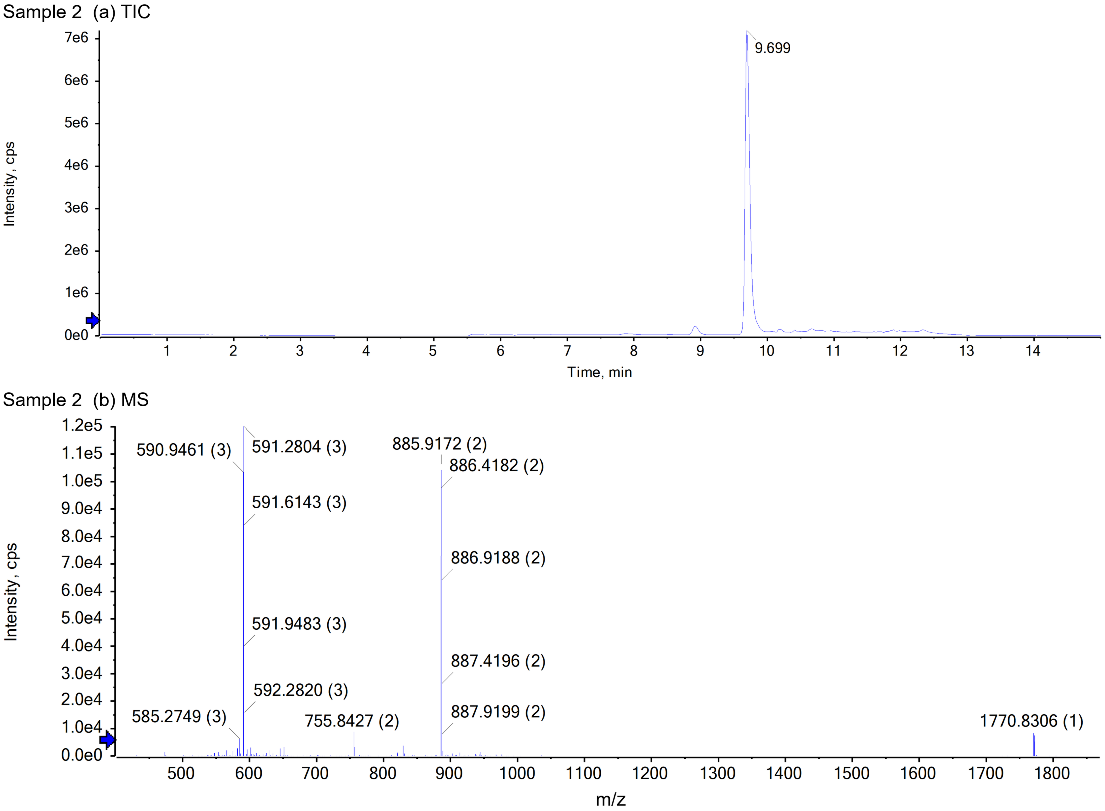


Fig. S1. LC–MS spectra of Sample 2. (a) Total ion current (TIC) chromatogram (main peak at 9.699 min); (b) mass spectrum (MS) across the 9.657–9.731 min extraction window.

The cyclized sequence of Sample 2 is IFCNKSMLMECWRI–$NH_2$ ($Cys^3$–$Cys^{11}$).

The cyclized sequence of Sample 3 is ATCIFDRRGRCFYI–$NH_2$ ($Cys^3$–$Cys^{11}$).

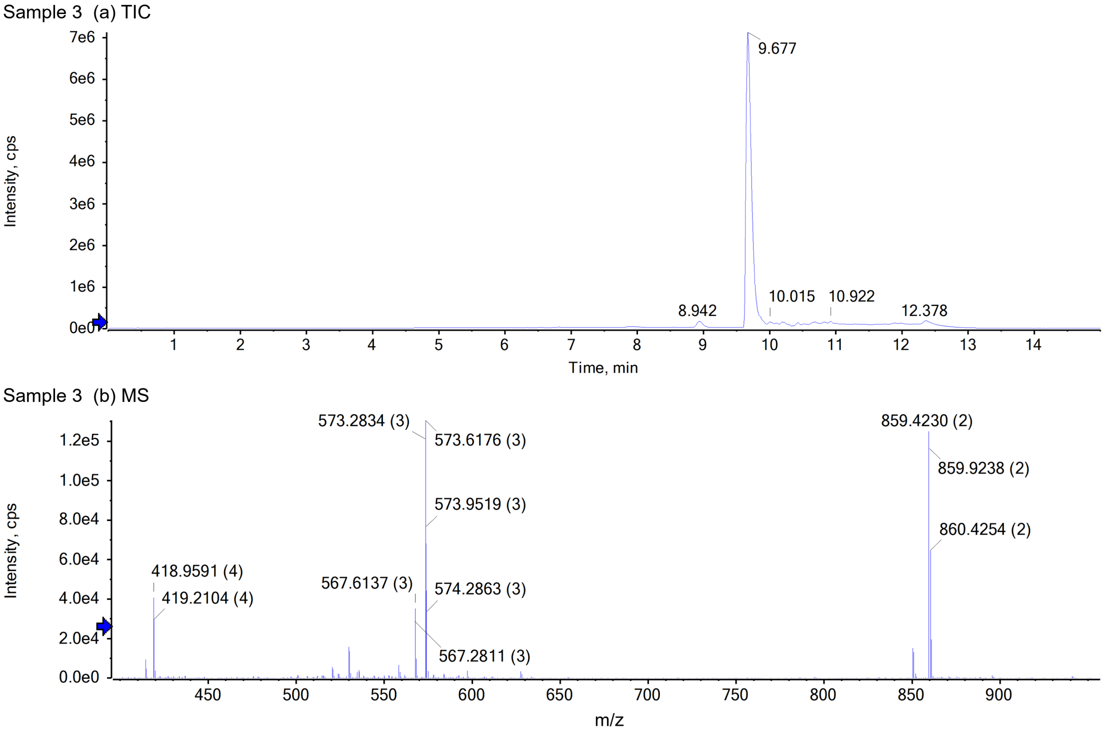


Fig. S2. LC–MS spectra of Sample 3. (a) Total ion current (TIC) chromatogram (main peak at 9.677 min); (b) mass spectrum (MS) across the 9.657–9.666 min extraction window.

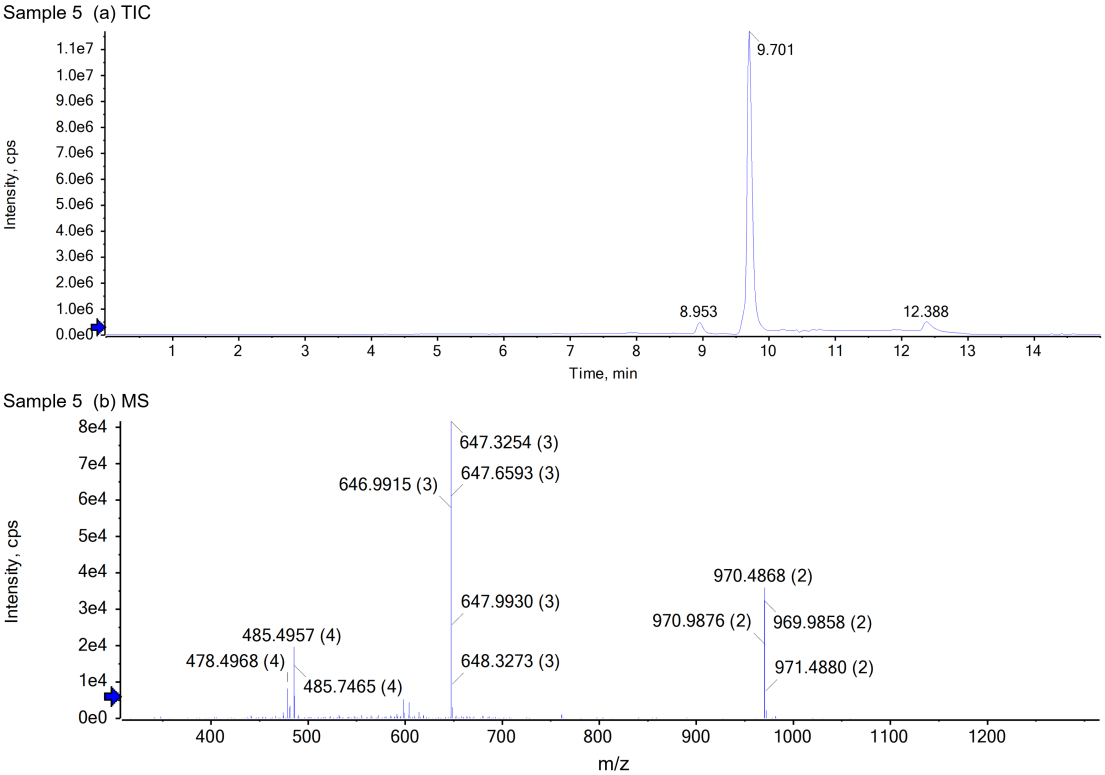



Fig. S3. LC–MS spectra of Sample 5. (a) Total ion current (TIC) chromatogram (main peak at 9.701 min); (b) mass spectrum (MS) across the 9.740–9.768 min extraction window.

The cyclized sequence of Sample 5 is CVLRFWKMGPAEFVRC–$NH_2$ ($Cys^1$–$Cys^{16}$).

The cyclized sequence of Sample 6 is CKNFSQSDSPC–$NH_2$ ($Cys^1$–$Cys^{11}$).

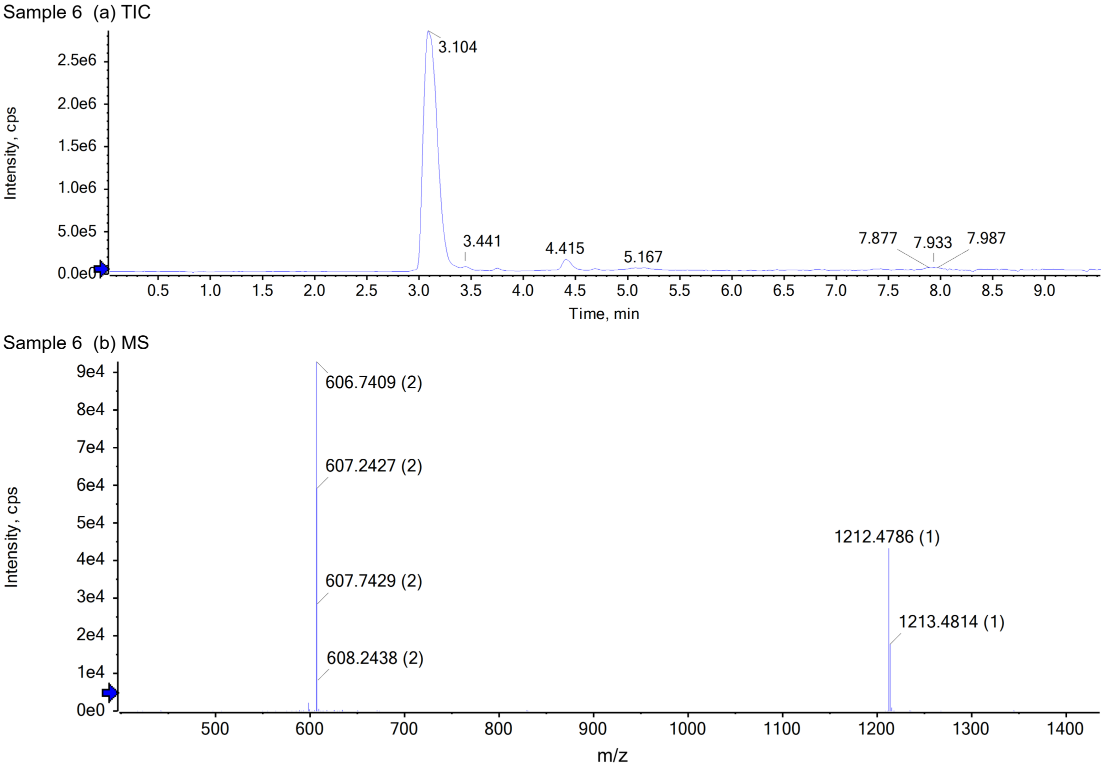



Fig. S4. LC–MS spectra of Sample 6. (a) Total ion current (TIC) chromatogram (main peak at 3.104 min); (b) mass spectrum (MS) across the 3.157–3.194 min extraction window.

#### Section S7. Data, Code, and Videos

The accompanying data package provides the complete ROS 2 closed-loop control and offline analysis source code, 3D assembly models and 3D-printable structural files, raw log archives from the continuous four-vial run and iodine flow-rate calibrations, frame-by-frame sampled images and binary masks, and original LC–MS analytical reports for all six peptide samples; directory organization and reproduction instructions are detailed in the README document at https://github.com/roscris/HighBot.

Supporting Video 1 (iodine_full_001.mp4) is a real-time camera preview recording captured during the continuous four-vial automated dosing run, encoded using host frame-reception timestamps while holding the preceding frame across inter-frame intervals. Supporting Video 2 (iodine_full_001_ROI.mp4) is an offline visual replay reconstructed from the fixed reaction observation region $R$, binary coloration mask $M$, valid observation domain $K$, valid colored pixel set $U$, and decision variables, preserving all 12,648 source image records and 7 spatiotemporal persistent endpoint events over a total duration of approximately 1107.27 s. Supporting Video 2 is a derived visual representation of the same four-vial experimental dataset and is not counted as a second independent experimental run.
